# Machine Learning-Assisted Lateral Flow Immunoassays for Semi-Quantitative Assessment of Indoor Allergens in Residential Dust

**DOI:** 10.64898/2026.12.16.774579

**Authors:** Nicholas Nastasi, Anindita Ganguly, Tang Yang, Olivia Farinas, Neeraja Balasubramaniam, Jenny Panescu, Chandrima Das, Hannah Myers, Ella Smetham, Christopher Timan, Nicholas Shapiro, Matthew Perzanowski, Pelagia-Irene Gouma, Rongjun Qin, Karen C. Dannemiller

## Abstract

Asthma morbidity is influenced by indoor allergen exposure in house dust, yet routine monitoring remains limited by reliance on centralized laboratory immunoassays. We developed an image-based lateral flow immunoassay (LFIA) platform integrated with machine-learning-assisted quantification to semi-quantitatively measure *Dermatophagoides farinae* allergen 1 (Der f 1), *Dermatophagoides pteronyssinus* allergen 1 (Der p 1), and *Blattella germanica* allergen 2 (Bla g 2). Performance was evaluated against a reference MARIA/Luminex assay using dust from 77 residences across a US National Survey (n=20) and an Ohio childhood asthma study (n=57). Reference measurements showed 42% of Bla g 2, 34% of Der f1, and 62% of Der p 1 samples below lower limits of quantification. LFIA-derived concentration significantly associated with reference measurements for Der f 1 (National Survey: R²=0.839, p<0.001; Asthma Study: R²=0.559, p<0.001) and Der p 1 (National Survey: R²=0.379, p <0.01; Asthma Study: R²=0.639, p<0.001). Bla g 2 was significantly associated in the Asthma Study (R²=0.600, p<0.001), though detection remained limited. Computational analyses outperformed visual assessment, particularly for dust mite allergens, demonstrating the feasibility of accessible point-of-care indoor allergen screening. These findings demonstrate feasibility of integrating allergen-specific lateral flow immunoassays with computational image analysis for semi-quantitative assessment of indoor allergens in residential dust.

## 1. Introduction

Humans spend most of their lives indoors, with up to 90% of daily time spent within enclosed environments such as homes, schools, workplaces, and childcare facilities [1]. Among these, indoor allergens associated with settled house dust represent a persistent and often unrecognized source of exposure, particularly in residential settings. Allergens originating from dust mites, cockroaches, rodents, and other biological sources have been associated with allergic sensitization, respiratory inflammation, and the development or exacerbation of allergic diseases [2], [3], [4]. Of particular concern are allergens derived from the dust mites *Dermatophagoides farinae* (Der f 1) and *Dermatophagoides pteronyssinus* (Der p 1), as well as the German cockroach *Blattella germanica* (Bla g 2), which are well-established contributors to allergen exposure in indoor environments [5]. In fact, exposure to these three allergens constitutes an important and ubiquitous source of substantial asthma morbidity [6], [7]. Because these allergens can accumulate within dust reservoirs and persist despite variations in airborne concentrations, their measurement provides an important opportunity to characterize indoor environmental conditions relevant to respiratory health.

A wide spectrum of adverse health outcomes, including allergic rhinitis, atopic dermatitis, chronic sinusitis, and asthma are associated with exposure to indoor allergens [5]. These conditions impose a substantial public health burden globally. Allergic rhinitis alone affects approximately 15% of the population in the United States and an estimated 500 million individuals worldwide, contributing to impaired quality of life, lost productivity, and increased healthcare utilization [8]. Individuals with asthma are particularly sensitive to indoor allergen exposure, with early-life environmental conditions playing a critical role in disease development and exacerbation [9], [10]. In households with children diagnosed with asthma, indoor allergen exposure remains a modifiable environmental risk factor that can influence symptom severity and disease management. Home-based environmental interventions that reduce indoor asthma triggers have been shown to improve asthma symptoms, and in some indoor-air interventions, reduced exposure has also been associated with lower medication burden in children with asthma. Often such interventions are implemented through cost-effective asthma homecare programs by visiting nurses or community health workers [11], [12], [13].

A critical distinction in allergen-related disease is the difference between sensitization and exposure. Sensitization refers to the presence of allergen-specific immunoglobulin E (IgE) and reflects an individual’s immunologic predisposition, whereas exposure refers to the concentration and persistence of allergens within the environment. Public health and clinical guidance, including frameworks emphasized by the National Heart, Lung, and Blood Institute (NHLBI), and Global Initiative for Asthma (GINA) [14] increasingly recognize that reducing clinically relevant environmental exposures, rather than acting solely asymptomatic sensitization, is central to preventing symptom exacerbation and improving health outcomes [15], [16].

Despite this recognition, routine measurement of indoor allergen exposure remains uncommon, largely due to the lack of accessible, practical tools that can be deployed outside of specialized laboratory settings. Conventional approaches rely predominantly on laboratory-based immunoassays, including enzyme-linked immunosorbent assays (ELISAs) and multiplex immunoassay platforms such as the Multiplex Array for Indoor Allergens (MARIA), which enable sensitive and specific quantification of allergens in environmental samples [17], [18]. Although these approaches provide reliable analytical measurements, they generally require specialized instrumentation, trained personnel, sample transportation with chain of custody documentation, and centralized laboratory processing. These requirements can increase costs and delay the availability of results, restricting their feasibility for repeated measurements, community-based environmental monitoring, and large-scale residential exposure assessments [19], [20]. Consequently, measurements obtained at a single time point may not adequately characterize the temporal and spatial heterogeneity of indoor allergen exposure, underscoring the need for accessible approaches that support more frequent environmental assessment. From an exposure science perspective, the absence of rapid, low-cost, and field-deployable measurement tools restricts the ability to characterize spatial and temporal variability in indoor allergen levels. Indoor environments exhibit substantial heterogeneity due to differences in housing characteristics, occupant behavior, presence of pets or pests, cleaning practices, and building age [21], [22]. In addition, study participants often move frequently making follow up data after initial visits challenging [23]. Without tools that enable decentralized and repeated measurements, exposure assessments are often limited to snapshot observations that may not accurately reflect chronic or cumulative exposure. Consequently, there is a growing need for accessible technologies that can support exposure screening and awareness rather than laboratory-grade quantification alone.

Point-of-care and point-of-use analytical technologies offer a potential strategy to overcome some of these limitations by reducing dependence on centralized laboratory infrastructure. Lateral flow immunoassays (LFIAs) are particularly attractive because of their relatively low cost, portability, rapid analytical response, and compatibility with straightforward visual interpretation. Their widespread application in medical diagnostics demonstrates the potential of paper-based immunoassays to provide accessible analytical information outside conventional laboratory environments. For environmental exposure assessment, LFIAs could offer a practical means of identifying allergens in dust and supporting the development of exposure-informed mitigation strategies. Importantly, precise laboratory-grade quantification may not be necessary for every environmental screening application. Semi-quantitative measurements capable of distinguishing relatively low from elevated allergen burdens may provide useful information for prioritizing further investigation, environmental interventions, and repeated monitoring [20]. However, translating LFIAs into reliable semi-quantitative environmental sensing platforms remains challenging.

A major limitation of conventional LFIA interpretation is the dependence of test-line intensity on multiple analytical and environmental factors beyond target analyte concentration. Variability in membrane properties, reagent distribution, sample composition, capillary flow, and nonspecific interactions can affect the development and appearance of test lines. These challenges are especially relevant for dust extracts, which contain heterogeneous mixtures of biological and nonbiological constituents that may influence assay performance. In addition, visual interpretation is inherently subjective, particularly for weakly positive signals, while digital image measurements can be affected by differences in illumination, color balance, image acquisition, and strip-to-strip variability. Collectively, these factors complicate the relationship between visible test-line intensity and allergen concentration, limiting the reliability of conventional LFIA readouts for semi-quantitative environmental applications.

Advances in digital imaging and computational analysis provide opportunities to address these limitations without substantially increasing the complexity of the underlying assay. Standardized image acquisition and color calibration can reduce variability associated with imaging conditions, while normalization of test-line signals against corresponding control lines can account for differences between individual assay strips [24], [25]. Beyond conventional intensity-based measurements, statistical modeling and machine-learning approaches can capture nonlinear relationships between image-derived features and target analyte concentrations. Feature-based regression models offer interpretable relationships between colorimetric signal and analyte abundance, whereas ensemble learning and deep learning methods can incorporate more complex image characteristics that may not be adequately represented by individual intensity measurements. Nevertheless, the relative advantages of these approaches depend on the availability of representative training data, assay-specific signal characteristics, and the robustness of image preprocessing. Their application to heterogeneous environmental samples therefore requires evaluation against established laboratory reference methods rather than reliance on calibration standards alone.

Here, we developed and evaluated an image-based lateral flow immunoassay platform for the semi-quantitative assessment of three prevalent indoor allergens: Der f 1, Der p 1, and Bla g 2. The platform integrates allergen-specific sandwich immunoassays with standardized digital imaging, color calibration, test-to-control-line normalization, and computational concentration prediction using statistical regression, random forest regression, and residual neural network models. We first investigated the relationship between LFIA image characteristics and known allergen concentrations, comparing alternative computational approaches for interpreting colorimetric signals. We subsequently evaluated the platform using dust extracts collected from 77 residential environments across two complementary studies, including geographically distributed households in the United States and homes of children with asthma. LFIA-derived allergen estimates were compared with measurements obtained using a reference MARIA/Luminex immunoassay to assess their performance in complex environmental matrices. We also examined associations between selected household characteristics and laboratory-measured allergen concentrations to contextualize the environmental relevance of the measurements. By integrating low-cost immunoassay sensing with computational image interpretation and residential sample validation, this study investigates the feasibility of an analytical approach that could support the future development of accessible point-of-care environmental allergen screening technologies.

The approach described here is intended to complement existing methods by enabling rapid, accessible, and exposure-relevant screening outside traditional laboratory settings. By lowering barriers to measurement, this system has the potential to enhance environmental exposure characterization, support exposure-informed interventions, and contribute to improved management of indoor environments, particularly for populations vulnerable to allergen-driven respiratory disease. The overall study framework, encompassing dust collection, allergen-specific lateral flow immunoassays, computational image-based concentration prediction, and evaluation of environmental screening potential, is illustrated in **Figure 1**.

**Fig. 1.**
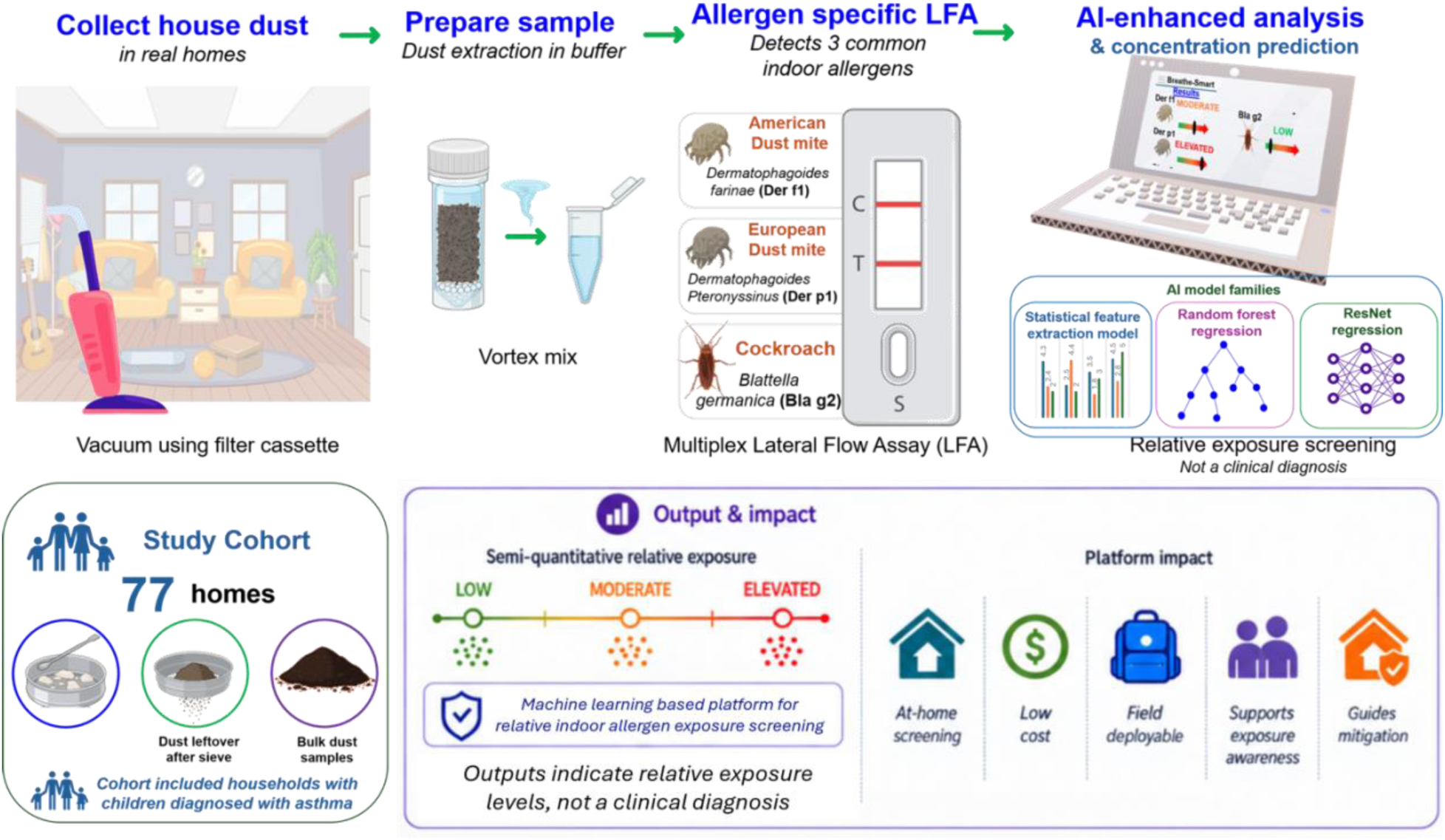
Schematic overview of the image-based lateral flow immunoassay platform for indoor allergen assessment. House dust collected from residential environments was processed for allergen extraction and analyzed using sandwich-format lateral flow immunoassays targeting Der f 1, Der p 1, and Bla g 2. Digital images of the resulting assays were analyzed using a computer-based computational workflow incorporating color calibration, signal normalization, and statistical and machine-learning models for semi-quantitative allergen concentration prediction. The platform was evaluated using samples from 77 residential environments, including 57 households of children with asthma and 20 geographically distributed US households, with MARIA/Luminex measurements serving as the reference method. The schematic also illustrates the potential application of this approach for accessible environmental allergen screening and exposure-informed mitigation.

## 2. Methods

### 2.1 Overview

In this study, we developed sandwich (non-competitive) based lateral flow immunoassays (LFIAs) for 3 common allergens that are found in the indoor environment including Bla g 2, Der p 1, and Der f 1. Sandwich LFIAs were used so that test line intensity would increase with increased allergen presence, and these assays were integrated with a computational image-analysis framework to estimate allergen concentrations from colorimetric test-line signals. Following assay development, calibration experiments were performed using eight known allergen quantities ranging from 0 to 10 ng per strip to characterize the relationship between test-line intensity and allergen concentration. LFIA strips were photographed using a standardized color calibration reference, and the resulting digital images were transferred to a computer for offline processing and analysis. Image preprocessing included color correction and test-to-control-line signal normalization, followed by concentration prediction using statistical regression, random forest regression, and residual neural network (ResNet) models. An agreement-based ensemble approach was subsequently employed to integrate predictions from the different models.

The developed platform was evaluated using dust samples collected from 77 residential environments across two complementary studies: the Better Recognition of Exposure to Asthma Triggers in the Home Environment using Smartphones (BREATHE-Smart) study and the Microbial Indicators of Latent Dampness (MOLD) study. Collected dust samples were sieved, subjected to protein extraction, and analyzed using the allergen-specific LFIAs. Computationally predicted allergen concentrations were normalized to the mass of extracted dust and compared with measurements obtained using a reference Multiplex Array for Indoor Allergens (MARIA)/Luminex immunoassay. This experimental framework enabled evaluation of both the analytical performance of the image-based LFIA platform and its applicability to complex residential dust samples.

### 2.2 Dust Collection from Residential Homes and Surveys

A total of 77 residential homes were surveyed and dust samples collected. This included 57 homes that were part of the Asthma Study (BREATHE-Smart) and 20 homes that were part of a National Survey (MOLD) study.

### 2.3 National Survey (MOLD)

Here, dust was collected from 20 different non-moisture damaged homes across the US from May 2024 to November 2025 [26]. Homes spanned multiple states and were selected to cover all four US Census Bureau-designated regions (Northeast, Midwest, South, and West) (**Figure 2**, **Table 1**). We used an online approach for participant recruitment via social media and email, similar to our previous study [27]. Instructions for dust collection provided to the participant over email for participant-collected vacuum dust. A Qualtrics survey (Qualtrics, Provo, UT) containing the consent form, as well as home and indoor environmental questions were used for screening participants. Participants were compensated for their participation. Recruitment and dust collection procedures were approved by The Ohio State University Behavioral Institutional Review Board (IRB) under study number 019B0457 for the duration of the study. Selected information about participating homes included in the study is shown in (**Table 1**).

**Figure 2.**
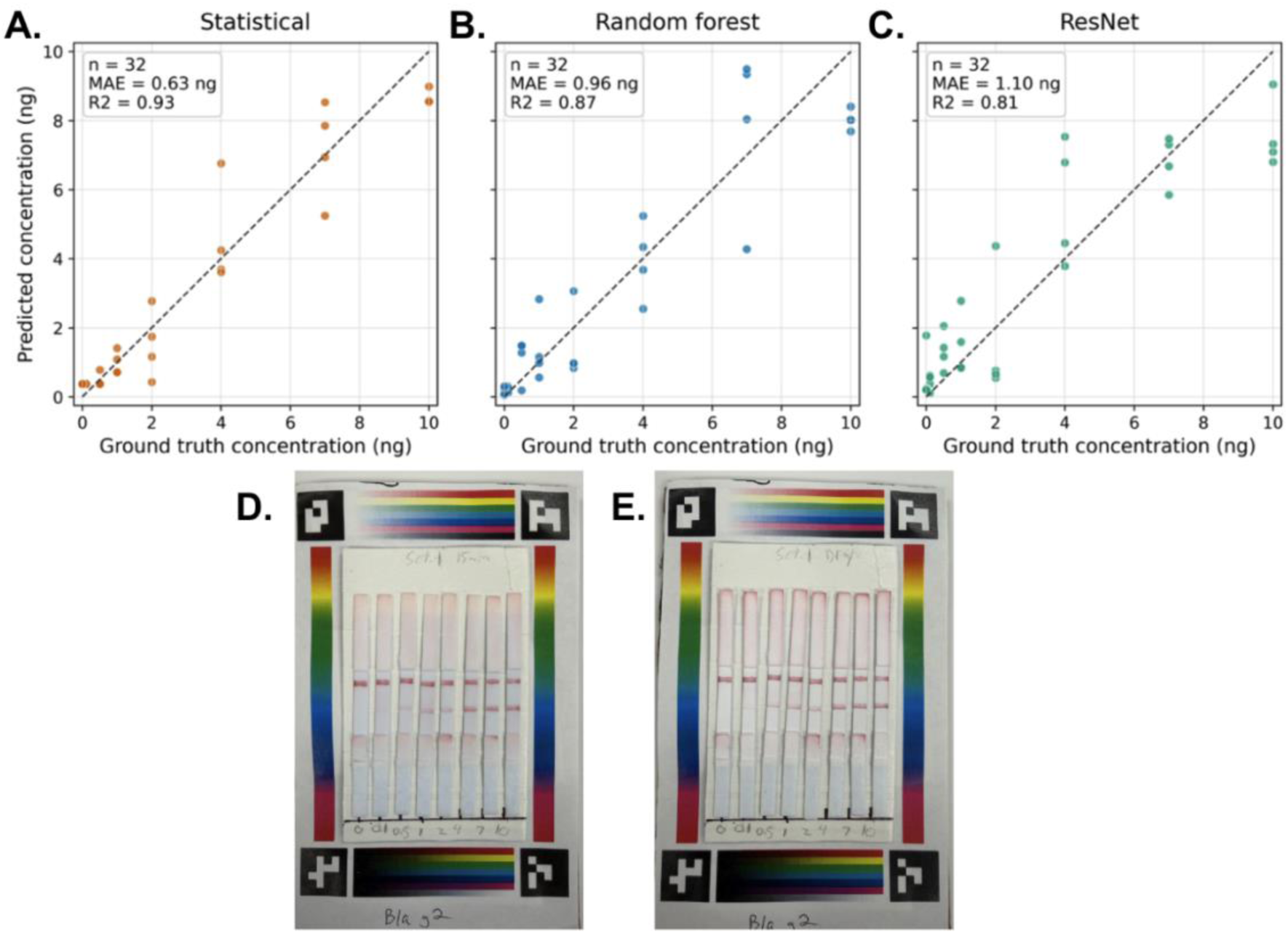
Machine learning-enabled prediction of allergen amounts from smartphone-acquired LFIA images. **(A–C)** Predicted versus reference Bla g 2 amounts obtained using the statistical feature-extraction, random forest, and ResNet regression models, respectively. Reference values represent known allergen amounts applied to the LFIA, whereas predicted values represent model-derived estimates from smartphone-acquired images. **(D–E)** Representative Bla g 2 calibration strips imaged after 15 min of assay development and following complete drying, respectively.

**Table 1.**
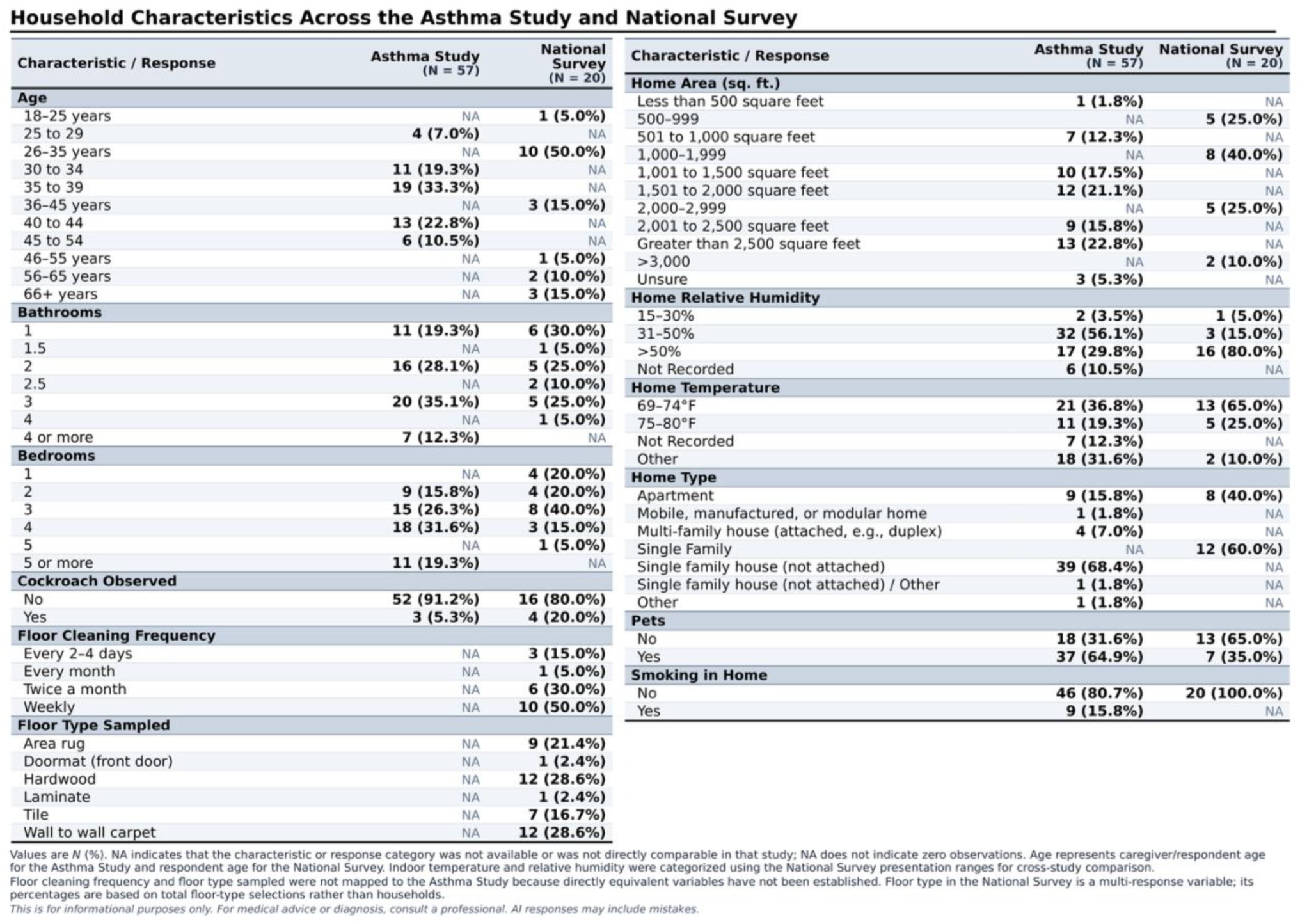
Household characteristics and indoor environmental conditions across the Asthma Study and National Survey cohorts.

### 2.4 Asthma Study (BREATHE-Smart)

Filter dust samples were collected from 57 homes by vacuuming from the kitchen, living room, and the child’s (the child with asthma who was listed on the online survey when signing up) bedroom for approximately 5 min across a 1 m^2^ area. Dust was vacuumed with a Miele Triflex HX2 Cordless Stick vacuum cleaner (Miele & Cie. KG, Gütersloh, Germany) that was attached to a 3D-printed (Form 3 Durable resin) adapter (Center for Design and Manufacturing Excellence, Ohio State University, Columbus, Ohio) and assembled with a 90 mm 5 um nylon filter (AZ Press Co., Peoria, Arizona). The nylon filter and dust collected were transferred into a 50-mL tube and labeled with participant ID, relative humidity, and temperature for each room. The tube was placed on ice packs in a cooler until arrival at the laboratory, where the tubes were stored at -20 °C. Bulk dust samples were collected by vacuuming across high-traffic areas of the participant’s home, including but not limited to living areas, hallways, dining rooms, and kitchens using a Makita XCV09 HEPA Backpack Vacuum (Makita Corporation, Anjō, Japan). Vacuum bags were placed into a plastic bag that was stored on ice packs in a cooler until arrival at the laboratory, where the bags were stored at -80 °C.

We designed two surveys to identify informational needs (within the enrolled population) about study-related topics such as asthma, allergies and environmental triggers, and perform hazard assessment in homes of children with asthma. The surveys, a quantitative online survey and a qualitative semi-structured questionnaire, were based on a modified version of the EPA Environmental Checklist [28].

The quantitative survey is a 20-30 minute multiple choice and true or false questionnaire that was administered through REDCap (Research Electronic Data Capture) to eligible participants. The online survey begins with informed consent and follows with questions in multiple subject areas: Demographic and Socioeconomic Attributes, Clinical History and Asthma Symptoms, and Home Environmental Assessment.

The qualitative survey is up to a 60-minute semi-structured questionnaire that was administered during the home visit in concurrence with sampling. The open-ended questions probed areas complementary to the quantitative survey topics, opinions about the allergen detection systems, aimed to contextualize the sampling and identify additional sampling sources and locations, as follows: Introduction, Consent, Environmental, and Visit Details, Asthmatic Child’s Clinical Profile, Health Assessment and Caregiver’s Knowledge, Home Environment and Allergens, and Allergen Measurement Systems: Concept, Adoption and Educational Needs. At the end of the interview, staff noted or inquired about floor types, presence of live house plants, pets and participant’s gender and relationship to the asthmatic child.

### 2.5 Antibodies and LFIA Materials

mAb Anti Der f 1 (MA6A8), mAb anti Der p 1/Der f 1 (MA4C1), natural Der f 1 (NA-DF1-1), natural Der p 1 (NA-DP1-1), mAb anti Der p 1(MA5H8), mAb anti Bla g 2 (MA1F3), mAb anti Bla g 2 (MA4C3), natural Bla g 2 (NA-BG2-1) antibodies were purchased from Indoor Biotechnologies (InBio) (Charlottesville, VA, USA). The control line antibody for all LFIAs was an AffiniPure™ F(ab’)_2_ Fragment Goat Anti-Mouse (GAM) IgG (H+L) and was purchased from Jackson Immunoresearch Inc. (West Grove, PA, USA). Gold conjugation kits (40 nm, 20 OD) were used as the indicator for all LFIAs and were purchased from Abcam (Waltham, MA, USA). Sample pads, conjugate pads, absorption pads, and nitrocellulose membranes (FF80HP Plus) were purchased from Radetec Diagnostics (Box Hill, Victoria, Australia). A BioStriper™ Liquid Dispensing System (Radetec Diagnostics, Box Hill, Victoria, Australia) was used to apply test and control line antibodies to nitrocellulose membranes.

### 2.6 Lateral Flow Assay Development

#### 2.6.1 Gold Conjugation Pads

Abcam Gold Conjugation Kits were used for all LFIAs and bound to each antibody using the protocol established by Abcam. The antibody conjugated gold nanoparticles were brought to a 20 µg/mL stock solution in 1/10 quencher and 1% Bovine Serum Albumin (BSA) solution and stored at 4°C until use. Each LFIA contained a unique gold-conjugated antibody, for Dust mite Der f 1 we used mAb6A8 anti-Der f 1 (MA6A8), for dust mite Der p 1 mab5H8 anti-Der p 1 (MA5H8) was used, and for German cockroach we used mAb1F3 anti-Bla g 2 (MA1F3). For each LFIA, the antibody/gold conjugate solution was brought to a final concentration of 2.5 µg/mL in a 10 mM Borate Buffer Solution (BBS) at pH 8.8 which contained 1% BSA, 0.05% Tween-20, and 0.02% NaCl, then 30 µL was applied to each conjugate pad. The conjugate pads were then dried at 37°C for 1 hour before assembly.

#### 2.6.2 Nitrocellulose Membrane and Sample Pad

We used nitrocellulose membrane (NC) (FF80HP Plus) which came preassembled on a backing card in 25 mm x 300 mm sheets. A BioStriper™ Liquid Dispensing System (Radetec Diagnostics, Box Hill, Victoria, Australia) was used to apply test and control line antibodies to the nitrocellulose membrane. Each test/control line antibody was suspended into a 10 mM BBS solution prior to application. For the German cockroach LFIA, the test line antibody mAb4C3 anti-Bla g 2 (MA4C3) was applied at a concentration of 0.15 µg per linear mm. For both dust mite LFIAs (Der f 1 and Der p 1), mAb4C3 anti-Der f 1/Der p 1 (MA4C1) was applied at 0.06 µg per linear mm. For control lines, all LFIAs use the Fragment Goat Anti-Mouse antibody (0.06 µg per linear mm for both dust mite LFIAs and 0.15 µg per linear mm for German Cockroach). All control lines were placed ∼ 18 mm from the start of the membrane (conjugate pad side) while all test lines were ∼10 mm from the start. The NC membrane was dried at 37°C for 1 hour and then was cut into 4 mm pieces for assembly. For the sample pad, a Tris-EDTA (TE) solution containing 1% BSA, 0.05% Tween-20, and 0.02% NaCl was made and 30 µL was applied to each sample pad. The sample pads were then dried at 37°C for 1 hour before assembly.

#### 2.6.3 LFIA Assembly

After all the LFIA components were pre-treated and dried, the LFIAs were assembled by first placing the absorption pad at the end of the NC membrane backing pad with a slight overlap onto the NC membrane. Then the conjugate pad was placed at the starting end of the NC membrane and the sample pad placed in front of the conjugate pad both slightly overlapping each material. The assembled LFIAs were stored at room temperature and used within 1 week of assembly.

#### 2.6.4 LFIA Calibrations

Prior to running dust sample allergen extracts on the LFIAs, we ran calibrations for each allergen to determine range of effectiveness and to train the app/program that will be used to estimate allergen concentration in unknown samples. For all allergens, 8 total solutions were made and 80 ul applied to LFIAs that dispensed a total of 0 (no allergen), 0.1, 0.5, 1, 2, 4, 7, and 10 total nanograms of allergen. These solutions were made in a running buffer containing 10 mM BBS, 1% BSA, 0.05% Tween-20, and 0.02% NaCl. A total of 4 sets of these 8 solutions were run for each allergen. Images were taken of each set of calibrations on a calibration color badge 15 minutes after dispensing the sample onto the LFIA as well as when the LFIAs was completely dried out (∼30-45 minutes). These images were transferred to a computer for image preprocessing, feature extraction, and computational model development. Statistical and machine learning models were developed to predict unknown allergen concentrations using image-derived features, including normalized test-to-control-line intensity ratios.

### 2.7 Allergen Extraction from Dust Samples and Running LFIAs

All dust samples collected from homes were either from a bulk dust bag which was a whole home vacuuming or from filters which were collected in three rooms in the home (bedroom, kitchen, and living room). For the filter samples, all three rooms were combined to collect enough dust for allergen extractions. Bulk dust samples for Asthma Study samples were only used if there was less than 25 mg of dust collected in the filter samples. For the National Survey samples, only bulk dust was collected. All dust samples were sieved to 300 µm before the extraction process. For each sample, 100 mg of sieved dust was placed into a 5 mL protein LoBind tube, then 2.5 mL of phosphate buffer saline with 0.05% Tween-20 (PBST) was added. The solution was gently vortexed then placed on an inverted mixer for 30 minutes at 25°C. The dust mixture was then centrifuged at 2,500 rpm and 4°C for 20 minutes. After centrifuging the supernatant was collected and run through a 0.22 µm polyether sulfone (PES) syringe filter into a 2 mL protein LoBind tube, where it was stored at -20°C until use.

To prepare dust samples for LFIAs, a 10 mM BBS solution with 2% BSA, 0.1 % Tween-20, and 0.04% NaCl was made a mixed 1:1 with the allergen extract solutions to bring to a final concentration that was the same as the LFIA calibration running buffers described above. The solution was mixed, then 80 ul was dispensed on to the assembled LFIA directly onto the sample pad.

### 2.8 Multiplex Array for Indoor Allergens (MARIA) assay

The LFIA-based allergens assessment was validated with the MARIA fluorescent array assay customized to simultaneously measure the same inhalable allergens targeted in the LFIA: cockroach (Bla g 2: *B. germanica* Aspartic Protease), two dust mite species, (Der f 1: *D. farinae* Cysteine Protease and Der p 1: *D. pteronyssinus* Cysteine Protease) [17]. The MARIA immunoassay kit is based on Luminex xMAP technology (DiaSorin S.p.A., Saluggia, Italy) and was obtained commercially from InBio (Charlottesville, VA).

MARIA Assay Buffer was prepared according to manufacturer’s instructions (InBio, Charlottesville, VA) by combining 1000 mL 1X PBS buffer, pH 7.4 (P3813; Sigma-Aldrich, MilliporeSigma, Burlington, MA), 10 g (1%) BSA (A7030; Sigma-Aldrich, MilliporeSigma, Burlington, MA) and 0.2 mL Tween-20 (BP337500; Fisher Scientific, Waltham, MA). The dust extracts in PBST were serially diluted at 1:1 and 1:9 extract to MARIA assay buffer. The diluted dust extracts, MARIA kit and freshly prepared MARIA Assay Buffer were taken to the Clinical and Translational Science Shared Resource (CTSSR) for assay preparation and analysis. The CTSSR analyzed 50 µL per well singlet for each of the diluted dust extracts according to manufacturer’s instructions with a Luminex 200 instrument (DiaSorin S.p.A., Saluggia, Italy). The data were formatted and analyzed according to InBio’s instructions for MARIA data processing and further analyzed.

Raw assay outputs including median fluorescence intensity (MFI), bead count, standard concentration, dilution factor, and replicate identifiers were exported from each assay run and processed using a custom analysis pipeline implemented in RStudio (version 2026.06.0+242). Three independent assay runs were analyzed separately using identical procedures and subsequently merged for downstream analyses. Calibration curves were generated independently for each analyte using assay standards included within each run. Standard concentrations were modeled against observed MFI values using a five-parameter logistic (5PL) regression model fit with the drm() function in the R package **drc**. Five-parameter logistic models are commonly recommended for immunoassays and multiplex bead-based assays because they accommodate asymmetry frequently observed in dose-response relationships over wide analytical ranges [29]. For each analyte, standard MFI measurements were summarized at each nominal concentration prior to model fitting. Calibration curves were generated only when at least six standard concentrations were available. To account for heteroscedasticity across the fluorescence range, weighted nonlinear regression was applied. Calibration performance was evaluated using the root mean square error (RMSE) and a pseudo-R^2^ statistic calculated as the squared Pearson correlation coefficient between observed and model-predicted MFI values. The lower limit of quantification (LLOQ) and upper limit of quantification (ULOQ) were defined as the minimum and maximum nominal standard concentrations included in the calibration curve, respectively. Final concentration values were converted from ng of Allergen per mL as output by the raw data to ng of Allergen per mg of collected dust in which the sample was extracted from. To retain all observations from samples that fell below LLOQ they were imputed as LLOQ/sqrt(2) while any that were above ULOQ were defined as 1.1 x ULOQ [30], [31]. A summary of quality metrics from Luminex analyses are shown in **Table S1**.

### 2.9 Associations between home characteristics and allergen concentrations

Associations between selected home characteristics and indoor allergen concentrations were evaluated for the Asthma Study, for which detailed household surveys were available. Analyses focused on home characteristics with plausible relevance to cockroach or dust-mite exposure, including reported cockroach presence, visible dust, bedroom wall-to-wall carpet, carpet elsewhere in the home, use of dust-mite covers, and indoor relative humidity. Luminex-measured allergen concentrations (ng allergen/mg dust) were used as the exposure outcome. Because allergen concentrations were right-skewed, binary household characteristics were compared using Wilcoxon rank-sum tests [32], while associations with continuous relative humidity were assessed using Spearman rank correlation [33]. To account for multiple comparisons, p-values were adjusted using the Benjamini-Hochberg false discovery rate procedure [34]. Selected associations are visualized in **Figures S2** and **S3**, and the full set of statistical results is summarized in **Table S4**.

### 2.10 Statistical and machine learning model

For concentration prediction, we evaluated three model families: a statistical feature-extraction model, random forest regression, and ResNet regression [Deep Residual Learning for Image Recognition] (**Figure S1**). The statistical model incorporated LFIA-specific prior knowledge that a low ng value sample should show none or little red signal in the test line, while higher allergen concentration should produce a darker red test line. Therefore, red-dominant pixels were extracted from the test and control lines, normalized by the paired control-line signal, and fitted to concentration. This statistical model with a prior-guided feature extraction approach reduces data demand in the small sample setting, interpretable and directly describes the visible red test line signal.

Random forest regression was used as a nonlinear feature-based model using extracted LFIA descriptors, including line intensities, test/control intensity ratios, channel statistics, and ROI-level signal summaries. Compared with the statistical model, RF can combine more weak or partially noisy features through threshold-based decision rules, reducing dependence on any single handcrafted feature. ResNet was included as an image-based deep learning model because it can learn spatial and color patterns directly from cropped LFIA images, without requiring all features to be manually defined.

Because no single model type was optimal for all cases, we customized a combined ensemble strategy for the final inference results (for detailed pseudocode please refer to supplementary), which used an agreement-based ensemble instead of selecting a single global best model. The statistical model was used as the first check for whether a visible red test line signal was present; when a red signal was detected, predictions from the statistical, RF, and ResNet models were grouped by agreement, and the final concentration was calculated from the closest prediction cluster. Confidence was assigned from the prediction range: narrow agreement indicated high confidence, while wider disagreement indicated lower confidence. This strategy reduces dependence on any single model and uses agreement as the main robustness criterion.

## 3. Results

### 3.1 Household characteristics and indoor environmental conditions

Household characteristics and indoor environmental conditions were evaluated across two independent study cohorts comprising 77 households, including 20 from the National Survey and 57 from the Asthma Study (**Table 1**). Single-family homes constituted the predominant housing type in both cohorts, with most households having three or more bedrooms. Indoor smoking was reported in 15.8% of households in the Asthma Study, whereas all National Survey participants reported smoke-free homes. Notable differences were observed in indoor environmental conditions and potential sources of allergen exposure between the two cohorts. Relative humidity exceeding 50% was reported in 80.0% of National Survey households compared with 29.8% of Asthma Study households. Conversely, pet ownership was more prevalent in the Asthma Study (64.9%) than in the National Survey (35.0%). Cockroach sightings were reported in 20.0% of National Survey households and 5.3% of Asthma Study households. Overall, the two cohorts encompassed a heterogeneous range of residential characteristics and indoor environmental conditions, providing a diverse set of dust samples for evaluating the performance of the developed LFIAs.

### 3.2 Machine learning-enabled quantification of indoor allergens

To enable quantitative interpretation of smartphone-acquired LFIA images, three regression approaches were evaluated: a prior-guided statistical feature-extraction model, random forest (RF), and a residual neural network (ResNet). Model performance was assessed across four modeling scenarios, comprising three allergen-specific datasets (Bla g 2, Der f 1, and Der p 1) and a combined dataset incorporating all three allergens. This approach enabled the assessment of allergen-specific prediction performance and the feasibility of a unified prediction framework across multiple allergen types. All main results were obtained after color calibration and stripe normalization, with additional preprocessing ablation studies provided in the supplementary information.

The predictive performance of the three models varied across allergen types (**Table 2**). For Bla g 2, the statistical model achieved the highest prediction accuracy, with a coefficient of determination (R²) of 0.93 and a mean absolute error (MAE) of 0.63 ng, outperforming both RF (R² = 0.87, MAE = 0.96 ng) and ResNet (R² = 0.81, MAE = 1.10 ng). For Der f 1, RF demonstrated the strongest predictive performance (R² = 0.87, MAE = 0.82 ng). For Der p 1, comparable performance was observed across the three models, with RF achieving the highest R² (0.73) and the statistical model yielding the lowest MAE (1.28 ng).

**Table 2.**
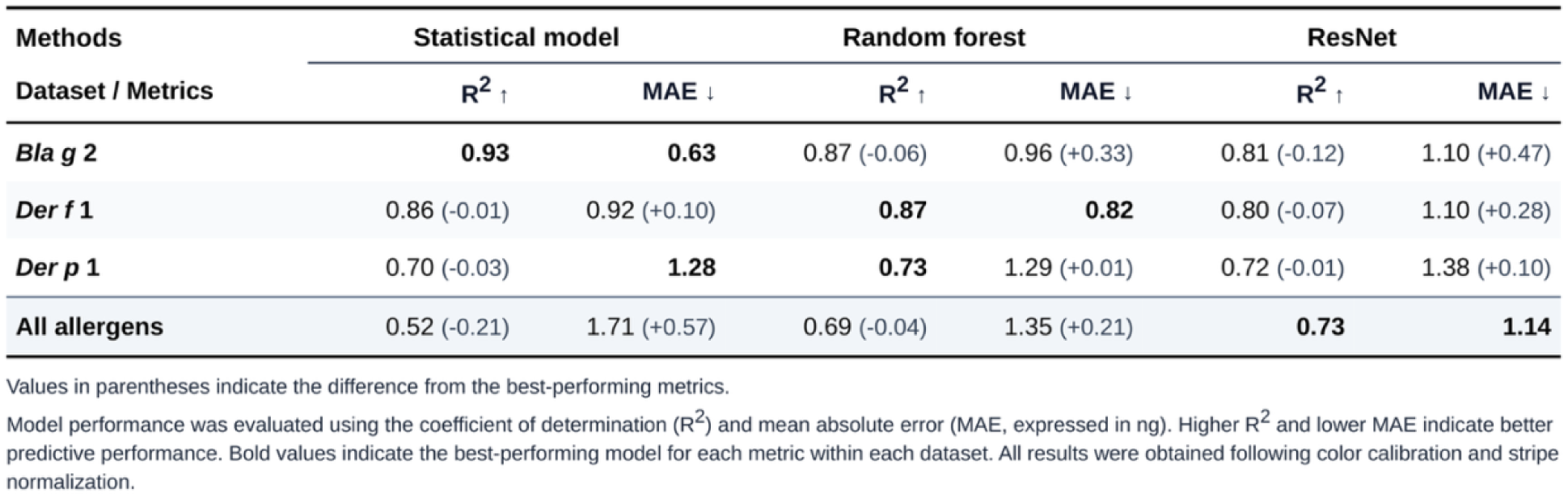
Comparative performance of regression models for LFIA-based allergen quantification.

| **Methods** | **Statistical model** |  | **Random forest** |  | **ResNet** |  |
| **Dataset / Metrics** | **R<sup>2</sup> ↑** | **MAE ↓** | **R<sup>2</sup> ↑** | **MAE ↓** | **R<sup>2</sup> ↑** | **MAE ↓** |
|---|---|---|---|---|---|---|
| ***Bla g* 2** | **0.93** | **0.63** | 0.87 (-0.06) | 0.96 (+0.33) | 0.81 (-0.12) | 1.10 (+0.47) |
| ***Der f* 1** | 0.86 (-0.01) | 0.92 (+0.10) | **0.87** | **0.82** | 0.80 (-0.07) | 1.10 (+0.28) |
| ***Der p* 1** | 0.70 (-0.03) | **1.28** | **0.73** | 1.29 (+0.01) | 0.72 (-0.01) | 1.38 (+0.10) |
| **All allergens** | 0.52 (-0.21) | 1.71 (+0.57) | 0.69 (-0.04) | 1.35 (+0.21) | **0.73** | **1.14** |

Values in parentheses indicate the difference from the best-performing metrics.
Model performance was evaluated using the coefficient of determination (R<sup>2</sup>) and mean absolute error (MAE, expressed in ng). Higher R<sup>2</sup> and lower MAE indicate better predictive performance. Bold values indicate the best-performing model for each metric within each dataset. All results were obtained following color calibration and stripe normalization.

When data from all three allergens were combined, ResNet achieved the strongest overall predictive performance (R² = 0.73, MAE = 1.14 ng), followed by RF (R² = 0.69, MAE = 1.35 ng) and the statistical model (R² = 0.52, MAE = 1.71 ng). The improved relative performance of ResNet on the combined dataset suggests that image-based deep learning may be better suited to accommodating inter-allergen variability, whereas prior-guided feature extraction is particularly effective within more visually consistent allergen-specific datasets. These findings highlight the complementary strengths of the three modeling approaches rather than a universally optimal prediction strategy.

Representative predicted-versus-reference allergen amounts for Bla g 2 are shown in **Figure 2A-C**. The statistical model demonstrated favorable prediction performance at the lower and upper boundaries of the calibration range by incorporating assay-specific prior knowledge relating test-line redness to allergen loading. This distinction is particularly relevant at low allergen amounts, where small numerical differences may correspond to meaningful changes in test-line visibility. For example, although the difference between 0 and 0.1 ng represents only 1% of the 0-10 ng calibration range, distinguishing an allergen-free sample from one containing a low allergen amount is important for exposure screening. Conventional regression objectives may assign relatively small penalties to errors within this range, particularly when training data are limited. Accordingly, the statistical model provides a mechanism for incorporating assay-specific signal characteristics, while RF and ResNet capture complementary feature-level and image-level variability.

### 3.3. Lateral Flow Assay and Luminex Result Summary

To evaluate the performance of the developed LFIA platform under real-world conditions, dust samples were collected from 77 residences across two independent study cohorts: 20 homes across different U.S. states participating in the National Survey and from 57 homes predominantly in Ohio with one in West Virginia, participating in the Asthma Study. All the dust samples were analyzed for the cockroach allergen Bla g 2 and the dust mite allergens Der p 1 and Der f 1 (**Figure 2**). In the National Survey, visually detectable LFIA test-line signals were observed in 0/20 (0%), 11/20 (55.0%), and 11/20 (55.0%) samples for Bla g 2, Der f 1, and Der p 1, respectively. Smartphone image-based analysis of the LFIAs yielded geometric mean allergen concentrations of 0, 1.56, and 0.78 ng/mg dust, respectively, with maximum concentrations of 5.01 and 5.20 ng/mg dust for Der f 1 and Der p 1. In comparison, Luminex-based measurements yielded geometric mean concentrations of 2.81, 0.64, and 0.15 ng/mg dust, with maximum concentrations of 47.0, 2.19, and 2.10 ng/mg dust for Bla g 2, Der f 1, and Der p 1, respectively. Geographic visualization of allergen concentrations revealed spatial variability across the sampled residences, with similarities in the distribution of dust mite allergens but differences in the magnitude of concentrations estimated by the two analytical approaches (**Figure 3**).

**Figure 3.**
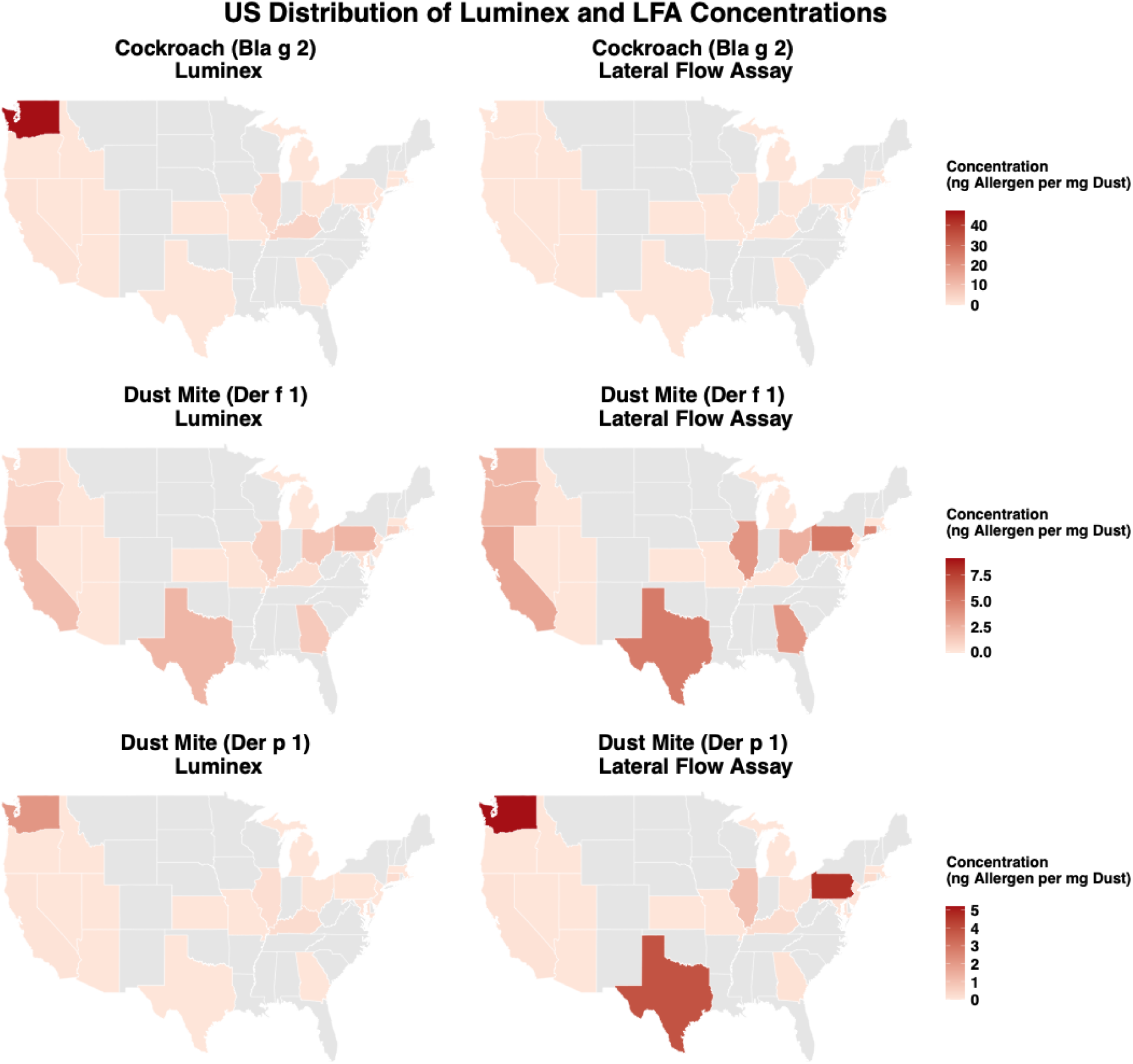
Geographic distribution of indoor allergen concentrations measured using laboratory-based and lateral flow assays. Spatial distribution of cockroach allergen Bla g 2 (**A, B**) and dust mite allergens Der f 1 (**C, D**) and Der p 1 (**E, F**) in dust samples collected across multiple U.S. states through the National Survey (n = 20 households). Allergen concentrations were determined using the Luminex-based reference method (**A, C, E**) and the developed LFIA platform (**B, D, F**). Color intensity represents allergen concentration expressed in nanograms of allergen per milligram of dust (ng/mg), with identical concentration scales used for both analytical methods within each allergen.

In the Asthma Study, visually detectable LFIA signals were observed in 1/57 (1.8%), 19/57 (33.3%), and 11/57 (19.3%) samples for Bla g 2, Der f 1, and Der p 1, respectively. The geometric mean allergen concentrations obtained using the LFIA analysis were 0.03, 0.48, and 0.27 ng/mg dust, with maximum concentrations of 1.94, 9.02, and 5.17 ng/mg dust, respectively. Corresponding Luminex-based measurements yielded geometric mean concentrations of 0.21, 0.26, and 0.08 ng/mg dust, with maximum concentrations of 3.45, 2.12, and 1.57 ng/mg dust, respectively (**Figure 4, Supplementary Table S2**).

**Figure 4.**
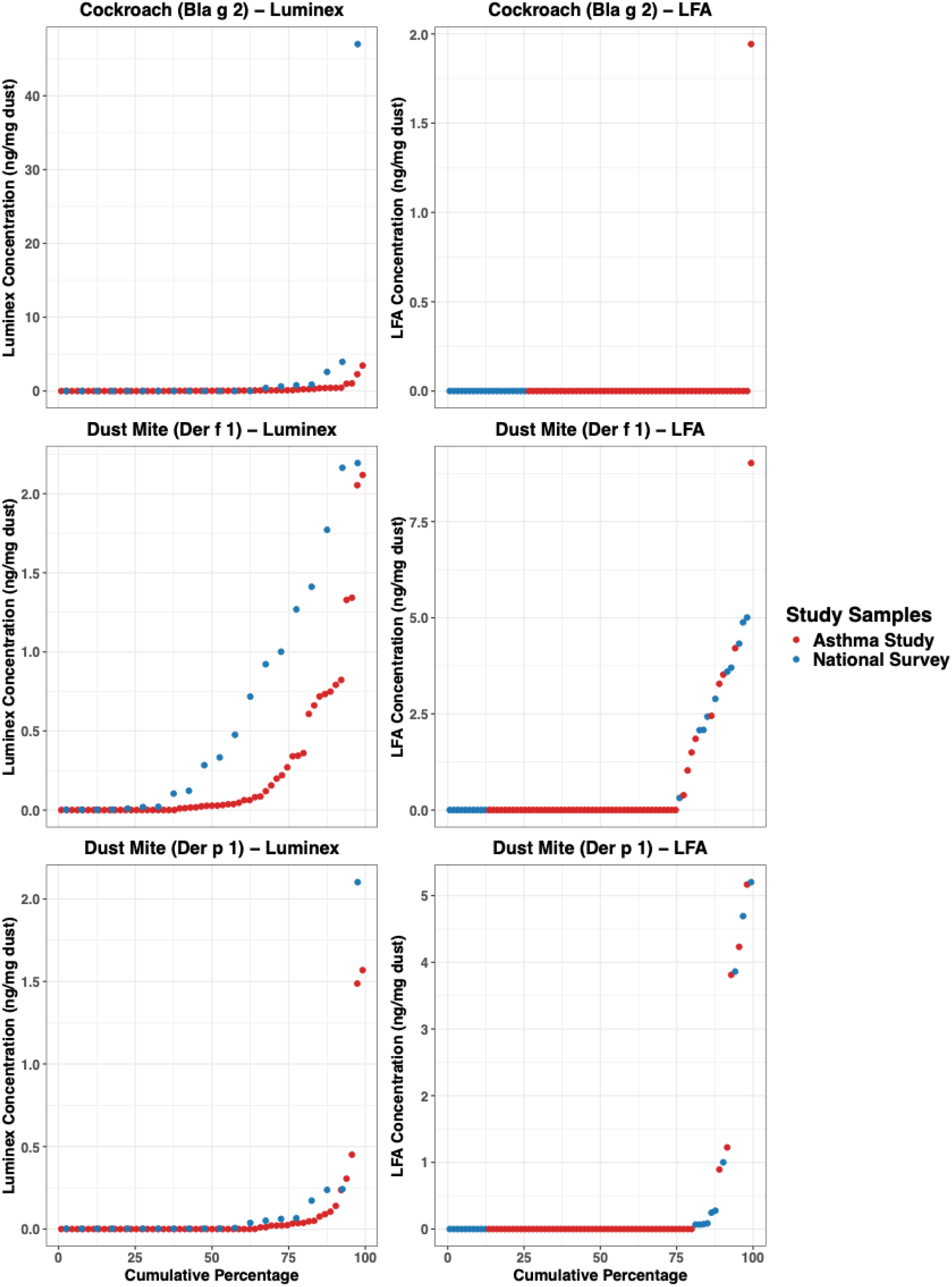
Cumulative distributions of indoor allergen concentrations measured using Luminex and lateral flow immunoassays. Cumulative distribution plots of cockroach allergen Bla g 2 (**A, B**) and dust mite allergens Der f 1 (**C, D**) and Der p 1 (**E, F**) in dust samples analyzed using the Luminex-based reference method (**A, C, E**) and the developed LFIA platform (**B, D, F**). Allergen concentrations are expressed in nanograms of allergen per milligram of dust (ng/mg). Red and blue data points represent samples collected through the Asthma Study (n = 57) and National Survey (n = 20), respectively. The distributions illustrate allergen-dependent differences in measured concentrations between the two analytical methods.

Across both cohorts, the LFIA platform yielded higher geometric mean concentration estimates for dust mite allergens and lower estimates for Bla g 2 compared with the Luminex-based reference measurements, indicating allergen-dependent differences between the two analytical approaches.

To explore the relationship between measured allergen concentrations and residential environmental characteristics, allergen measurements were further evaluated alongside participant-reported cockroach sightings and indoor relative humidity. Bla g 2 was detected in samples from households reporting cockroach sightings, as well as in households without reported sightings, highlighting the potential for allergen exposure in the absence of visible pest activity (**Supplementary Figures S2A and S3A**). Exploratory analysis of indoor relative humidity revealed higher Der f 1 concentrations among households with relative humidity below 40% or above 60%, whereas higher Der p 1 concentrations were observed primarily at relative humidity above 60% (**Supplementary Figures S2B-C**).

### 3.4 Cross-cohort evaluation of LFIA-derived allergen measurements against Luminex

The developed LFIA platform demonstrated consistent positive associations with Luminex-based reference measurements for both dust mite allergens across two independent household cohorts (**Figure 5**). For Der f 1, strong linear associations were observed in the National Survey (R² = 0.839, p < 0.001) and the Asthma Study (R² = 0.559, p < 0.001), despite differences in household characteristics and indoor environmental conditions between the two cohorts. Similarly, LFIA-derived Der p 1 concentrations were positively associated with Luminex measurements in both the National Survey (R² = 0.379, p < 0.01) and the Asthma Study (R² = 0.639, p < 0.001). The consistency of these associations across geographically and environmentally distinct cohorts supports the applicability of the developed LFIA platform for dust mite allergen assessment beyond controlled laboratory calibration.

**Figure 5.**
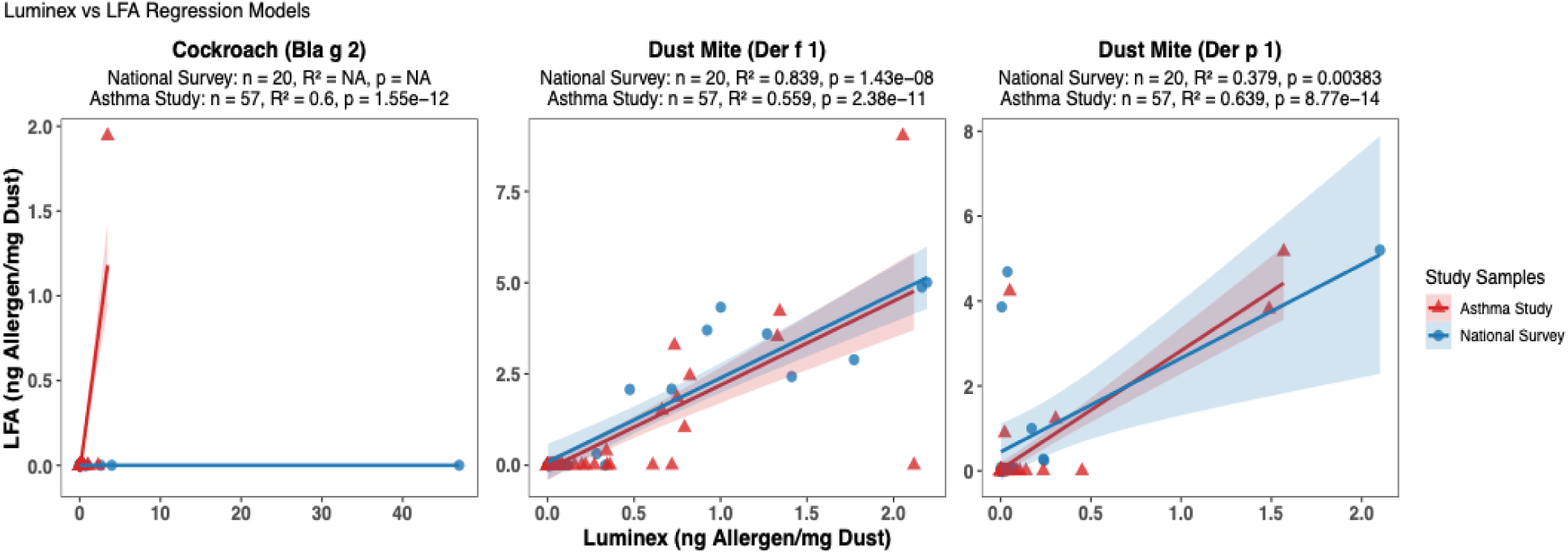
Comparison of LFIA and Luminex-based allergen measurements in dust samples. Linear regression analyses of allergen concentrations determined using the Luminex-based reference method and the developed LFIA platform for Bla g 2 (**A**), Der f 1 (**B**), and Der p 1 (**C**). Red triangles represent samples from the Asthma Study (n = 57), and blue circles represent samples from the National Survey (n = 20). Solid lines represent cohort-specific linear regression fits, with shaded regions indicating confidence intervals. Allergen concentrations are expressed in nanograms of allergen per milligram of dust (ng/mg). Coefficients of determination (R²) and corresponding p-values are indicated for each allergen and study cohort. Regression statistics were not estimable for Bla g 2 in the National Survey because all LFIA-derived measurements were zero.

In contrast, the performance of the Bla g 2 LFIA was limited by the low frequency of detectable test-line signals in dust samples. Although regression analysis yielded a positive association in the Asthma Study (R² = 0.600, p < 0.001), this result was predominantly driven by a single LFIA-positive sample and should therefore be interpreted with caution. No positive LFIA measurements were obtained for Bla g 2 in the National Survey, precluding meaningful regression analysis.

Collectively, the reproducibility of positive associations for Der f 1 and Der p 1 across both study cohorts supports the potential of LFIAs as accessible tools for decentralized assessment of indoor dust mite allergen exposure. The allergen-dependent differences in performance, particularly for Bla g 2, highlight the need for further optimization of analytical sensitivity and quantitative agreement with laboratory-based measurements.

### 3.5 Threshold-based classification of indoor allergen exposure

The performance of the developed LFIA platform for threshold-based allergen exposure screening was evaluated using Luminex measurements as the reference method. Both model-derived LFIA predictions and visual interpretation of test-line signals were evaluated. Rather than using the analytical detection limits of the Luminex assays to define reference-positive samples, exposure thresholds previously associated with adverse respiratory health outcomes were selected. For the dust mite allergens Der f 1 and Der p 1, a threshold of 2 µg allergen/g dust was used, based on previously reported associations with allergic sensitization. [6] For Bla g 2, a threshold of 2 µg/g dust was applied. [35] For model-derived LFIA predictions, empirically determined detection thresholds of 2, 4, and 7 ng of allergen per assay were used for Bla g 2, Der f 1, and Der p 1, respectively (**Supplementary Table S3**).

Across the 77 dust samples, model-derived LFIA predictions demonstrated high specificity (90–100%) and overall classification accuracy (90–97%), although sensitivity varied considerably among allergens (Figure 6, Table 3). For Bla g 2, 73 of 77 samples were correctly classified, yielding 100% specificity and 94.8% accuracy. However, sensitivity was limited to 20.0%, with four of five reference-positive samples classified as negative. For Der f 1, the platform achieved 75.0% sensitivity, 90.4% specificity, and 89.6% accuracy. For Der p 1, the platform achieved 100% sensitivity, 97.4% specificity, and 97.4% accuracy, although only one sample exceeded the reference exposure threshold.

**Figure 6.**
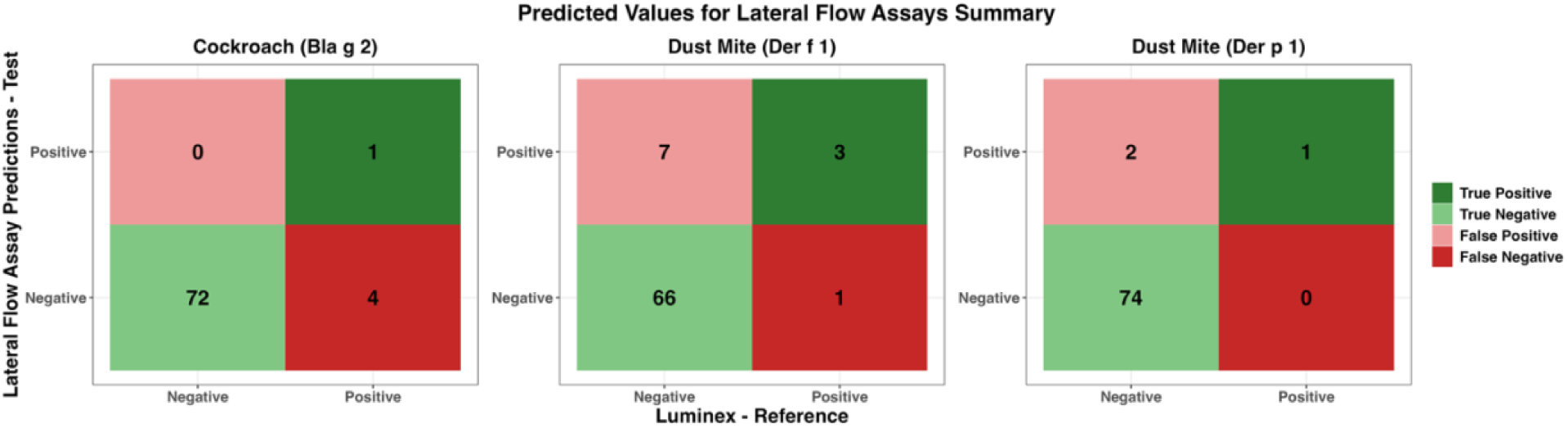
Comparison of model-predicted LFIA results with Luminex reference measurements. Confusion matrices showing the classification outcomes for Bla g 2 (A), Der f 1 (B), and Der p 1 (C) across 77 dust samples. Numerical values within each cell represent the number of true-positive, true-negative, false-positive, and false-negative classifications.

**Figure 7.**
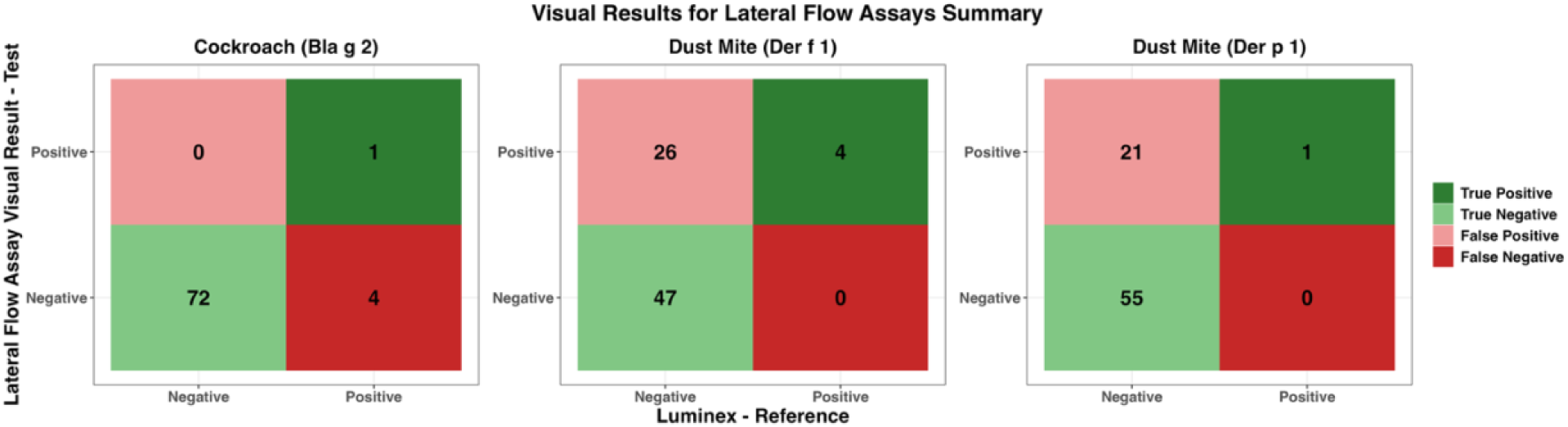
Comparison of visually interpreted LFIA results with Luminex reference measurements. Confusion matrices showing the classification outcomes based on the presence or absence of visible LFIA test lines for Bla g 2 (**A**), Der f 1 (**B**), and Der p 1 (**C**) across 77 dust samples.

**Table 3.** Threshold-based classification performance of model-derived LFIA predictions relative to Luminex reference measurements. Sensitivity, specificity, positive predictive value (PPV), negative predictive value (NPV), overall accuracy, and Cohen’s κ were determined for Bla g 2, Der f 1, and Der p 1 across 77 dust samples from the National Survey (n = 20) and Asthma Study (n = 57).

| **Allergen** | **Sensitivity (%)** | **Specificity (%)** | **PPV (%)** | **NPV (%)** | **Accuracy (%)** | **Cohen's κ** |
|---|---|---|---|---|---|---|
| Cockroach (Bla g 2) | 20 | 100 | 100 | 95 | 95 | 0.32 |
| Dust Mite (Der f 1) | 75 | 90 | 30 | 99 | 90 | 0.38 |
| Dust Mite (Der p 1) | 100 | 97 | 33 | 100 | 97 | 0.49 |

**Table 4.** Threshold-based classification performance of visually interpreted LFIAs relative to Luminex reference measurements.

| Allergen | Sensitivity (%) | Specificity (%) | PPV (%) | NPV (%) | Accuracy (%) | Cohen's κ |
|---|---|---|---|---|---|---|
| Cockroach (Bla g 2) | 20 | 100 | 100 | 95 | 95 | 0.32 |
| Dust Mite (Der f 1) | 100 | 64 | 13 | 100 | 66 | 0.16 |
| Dust Mite (Der p 1) | 100 | 72 | 5 | 100 | 73 | 0.06 |

Negative predictive values ranged from 94.7% to 100% across the three allergens. However, Cohen’s κ values indicated only fair-to-moderate agreement beyond chance. Collectively, these results support the potential of the developed platform for threshold-based dust mite allergen screening, while highlighting the need for improved Bla g 2 detection sensitivity and further validation using a larger number of samples exceeding the selected exposure thresholds.

Performance metrics were calculated across 77 dust samples using Luminex-based classifications as the reference. Visual LFIA classifications were based on the presence or absence of a visible test-line signal. PPV, positive predictive value; NPV, negative predictive value. Balanced accuracy represents the arithmetic mean of sensitivity and specificity. Cohen’s κ measures classification agreement beyond chance.

Overall, model-assisted LFIA interpretation improved the specificity of threshold-based dust mite allergen screening compared with visual scoring alone. False-positive classifications were reduced by 73.1% for Der f 1 and 90.5% for Der p 1, with corresponding improvements in overall classification accuracy. These improvements were achieved while maintaining high negative predictive values (98.5–100%) for both dust mite allergens, although sensitivity for Der f 1 decreased from 100% to 75%. No improvement in classification performance was observed for Bla g 2. These findings highlight the added value of model-based interpretation of LFIA results for classifying dust mite allergen concentrations relative to established exposure thresholds.

## 4. Discussion

This study evaluated a lateral flow immunoassay (LFIA) platform combined with digital image analysis and computational modeling for the semi-quantitative measurement of common indoor allergens in dust. The relationship between LFIA-derived allergen concentrations and those obtained using the reference MARIA/Luminex method was strongly analyte-dependent. Der f 1 demonstrated the strongest relationship between predicted and reference concentrations, followed by Der p 1, whereas Bla g 2 predictions occupied a relatively narrow concentration range and did not reproduce the broader distribution observed using Luminex. Furthermore, model-assisted interpretation of LFIA images improved threshold-based classification performance for dust mite allergens compared with conventional visual interpretation, particularly by reducing false-positive classifications. Collectively, these findings demonstrate the feasibility of integrating lateral flow immunoassays with computational image analysis for residential allergen assessment while highlighting the importance of analyte-specific optimization of analytical sensitivity, calibration range, and predictive performance.

The Der f 1 assay provided the strongest proof of concept. The relationship between predicted and reference concentrations suggests that the LFIA platform captured relative differences in Der f 1 burden among dust samples despite the inherent heterogeneity of the environmental sample matrix. Dust represents a complex mixture of biological and non-biological constituents, including proteins, particulate matter, pigments, and chemical residues, which may influence capillary flow, nonspecific binding, background coloration, and antibody–antigen interactions. The performance of the Der f 1 assay supports the combined use of analyte-specific antibodies, test-to-control-line normalization, color-calibrated imaging, and computational interpretation for semi-quantitative environmental assessment. Rather than reproducing laboratory-derived concentrations with equivalent analytical precision, the potential value of this approach lies in differentiating residential samples with varying levels of allergen burden and identifying environments that may benefit from targeted mitigation.

The Der p 1 assay exhibited a statistically significant but weaker relationship with reference measurements. More than half of the Der p 1 reference measurements were below the Luminex lower limit of quantification (LLOQ), limiting the number of quantifiable observations available to characterize the relationship between the two methods. Consequently, the observed relationship may have been disproportionately influenced by a relatively small number of higher-concentration samples. Nevertheless, the LFIA distinguished several samples with elevated Der p 1 concentrations from those exhibiting minimal analytical signals. These findings suggest that the current assay may be better suited to identifying elevated allergen burden than resolving subtle concentration differences near the lower end of the analytical range.

In contrast, the Bla g 2 assay exhibited limited concentration discrimination, with predicted values failing to reproduce the broader distribution of reference measurements. The relatively low frequency of quantifiable Bla g 2 concentrations across both the National Survey and Asthma Study cohorts further complicated the evaluation of assay performance. Differences in antibody affinity, analytical sensitivity, matrix interference, and calibration characteristics may have contributed to the observed performance, although their individual contributions were not established in the present study. The contrasting performance of the three assays underscores an important challenge in the development of multi-allergen environmental detection platforms: a common assay architecture and computational framework do not necessarily translate into equivalent analytical performance across different molecular targets.

Beyond concentration prediction, an important finding of this study was the improvement in threshold-based classification achieved through computational interpretation of LFIA images. Compared with conventional visual interpretation, model-derived predictions reduced false-positive classifications by 73.1% for Der f 1 and 90.5% for Der p 1, with corresponding improvements in overall classification accuracy. Negative predictive values remained high (98.5–100%) for both dust mite allergens, although sensitivity for Der f 1 decreased from 100% to 75%. These findings highlight an important trade-off between sensitivity and specificity in environmental allergen screening. Excessive false-positive classifications could lead to unnecessary mitigation measures and associated expenditures, whereas false-negative classifications could result in missed opportunities for exposure reduction. Computational interpretation therefore offers a means of improving the specificity and standardization of LFIA interpretation beyond conventional visual assessment alone. However, the absence of comparable improvement for Bla g 2 indicates that computational modeling may not fully compensate for limitations in the underlying analytical performance of individual immunoassays.

The National Health and Nutrition Examination Survey (NHANES) 2005–2006 household-dust component provides an important historical benchmark for residential allergen exposure assessment in the United States [36]. Large-scale population studies such as NHANES have demonstrated the utility of standardized dust collection and laboratory-based immunoassays for characterizing residential allergen burden. Although established laboratory methods, including multiplex allergen assays, provide sensitive quantitative measurements, their dependence on specialized instrumentation and sample-processing infrastructure limits their accessibility for routine household monitoring. The objective of the present platform is not to replace these established analytical methods or replicate their analytical sensitivity, but to complement them through a portable and interpretable approach to allergen assessment. Such an approach could facilitate more frequent environmental monitoring and support the identification of households where further investigation or targeted mitigation may be warranted.

Accessible allergen detection can bridge the gap between environmental exposure assessment and actionable household intervention. Laboratory-based measurements provide valuable information about residential allergen burden, but translating this information into practical exposure reduction strategies remains a challenge. A portable LFIA-based platform could help address this gap by supporting more accessible allergen assessment and the efficient allocation of resources toward household mitigation. However, successful implementation of such technologies must be accompanied by appropriate educational strategies to ensure that household occupants can understand and effectively respond to the results. For instance, a previous study of parents of children with asthma reported that fewer than half recognized common indoor allergen sources, including cockroaches, and only 23% could define the term “allergen” [37]. Educational interventions have also been shown to improve asthma-related outcomes [38], emphasizing the importance of integrating environmental allergen detection with broader asthma education and management strategies. In this context, point of care allergen detection could become part of an exposure-informed environmental health interventions, using household allergen measurements to guide targeted mitigation and preventive care.

## 5. Current Limitations and Future Research Directions

The present findings should be interpreted considering several analytical, computational, and translational limitations commonly present in indoor environmental studies. The relatively small validation cohorts and substantial proportion of reference measurements below the Luminex LLOQ limited the evaluation of assay performance across the full range of environmentally relevant allergen concentrations, particularly for Der p 1 and Bla g 2. Furthermore, the inherently uneven distribution of allergen concentrations may have influenced threshold-based classification performance. Although computational interpretation improved specificity for dust mite allergens, the accompanying reduction in sensitivity for Der f 1 highlights the need for further optimization of classification thresholds. The high negative predictive values observed in this study should also be interpreted in the context of the prevalence of samples exceeding the selected allergen thresholds. Independent validation using larger and more diverse residential cohorts will be necessary to establish the generalizability of these findings.

Future studies will need to establish assay repeatability, lot-to-lot variability, storage stability, inter-operator variation, and robustness across different smartphone models and illumination conditions [39], [40], [41]. Moreover, the current sample preparation workflow requires sieving, mixing, centrifugation, filtration, and controlled storage of dust samples. Although smartphones were used for image acquisition, subsequent image processing and concentration prediction were performed on a computer and full smartphone integrate will require additional work.

From a computational perspective, nonuniform illumination, particularly localized shadows with sharp boundaries, may selectively affect portions of the color reference board, assay strip, or region of interest. Although preprocessing can mitigate global color biases and strip-level variability, it cannot fully recover locally distorted or missing color information. Future work should therefore investigate more robust illumination correction methods, standardized image acquisition procedures, and automated image-quality assessment. The predictive models also exhibited dataset-dependent limitations. The statistical feature-extraction model relies on the expected relationship between allergen concentration and test-line color intensity, whereby increasing allergen concentrations generally produce stronger test-line signals within the calibrated assay range. Differences in visual response across allergen types may limit the generalizability of this approach. Random forest regression reduces dependence on individual features by combining multiple extracted descriptors but remains constrained by the quality and representativeness of those features. ResNet-based regression offers the capacity to capture more complex image-level characteristics; however, given the limited training dataset, it may learn dataset-specific patterns rather than generalizable LFIA response characteristics. Expanding the training dataset to encompass a broader range of allergen concentrations, assay batches, environmental matrices, and imaging conditions, together with independent external validation, may improve model robustness and generalizability in future studies.

Eventually, successful translation of the platform will require prospective usability studies involving household occupants, caregivers, and healthcare professionals, including nurses participating in home-based asthma management programs. Beyond analytical performance, future studies should investigate whether access to rapid allergen measurements improves household decision-making, facilitates targeted mitigation, reduces allergen exposure, and ultimately contributes to improved asthma-related outcomes.

## 6. Conclusions

This study demonstrates the feasibility of integrating lateral flow immunoassays with computational image analysis for semi-quantitative assessment of indoor allergens in residential dust. Der f 1 provided the strongest proof of concept, Der p 1 demonstrated potential for elevated allergen burden detection, and Bla g 2 requires further analytical optimization and validation using residential samples with a broader concentration distribution. Model-assisted interpretation improved the specificity and overall classification accuracy for dust mite allergens compared with conventional visual assessment, highlighting the added value of computational analysis in portable environmental detection. With further analytical validation, simplified dust extraction, and integration into a user-accessible mobile platform, this approach could complement conventional laboratory methods by enabling rapid, repeated, and allergen-specific assessment of indoor environments. Ultimately, such technologies could help bridge the gap between clinical recognition of allergen sensitization and targeted household exposure reduction.

## Acknowledgments

We thank The Clinical and Translational Science Shared Resource at The Ohio State University Comprehensive Cancer Center and Cancer Center Support Grant (P30 CA016058) for performing the Luminex assay. We acknowledge some early detection work completed by Ethan Hessick and assistance with some home visits from Jonathan King. We would like to thank some of the technical team from Indoor Biotechnologies, including Dr. Kristina Reid Black for assistance with Luminex analysis and Dr. Martin Chapman. We would also like to thank John Li (Radetech Diagnostics, Inc) for assistance with the lateral flow assay, AZ Press Co LLC (Peoria, AZ) for bespoke finishing of nylon mesh filters for dust collection, Carmen’s Vacuum (Westerville, OH) for use of their showroom and expertise in testing vacuums selected for dust collection, CDME. We would also like to thank participants for the donation of their time and samples.

## Data Availability Statement

Data, analytic methods, and study materials will be made available to other researchers upon reasonable request.

## Author Contributions

KCD conceived the idea. Funding was obtained by KCD, CT, RQ, MP, and PG. CT, KCD, and JP obtained IRB approval. KCD oversaw the project. OF, CD, NB, AG, NN, JP obtained samples and worked on related data. NN developed LFIAs, processed all samples, and analyzed Luminex/LFIA data. TY, RQ, HM, and ES worked on digital image analysis. NN, AG, and KCD wrote the initial version of the manuscript. All authors reviewed, edited, and approved the final version of the manuscript.

## References

[1] N. E. Klepeis et al., “The National Human Activity Pattern Survey (NHAPS): a resource for assessing exposure to environmental pollutants,” J. Expo. Anal. Environ. Epidemiol., vol. 11, no. 3, pp. 231–252, May 2001.

[2] P. Gao, “Sensitization to cockroach allergen: immune regulation and genetic determinants,” Clin. Dev. Immunol., vol. 2012, p. 563760, Jan. 2012.

[3] D. C. Do, Y. Zhao, and P. Gao, “Cockroach allergen exposure and risk of asthma,” Allergy, vol. 71, no. 4, pp. 463–474, Apr. 2016.

[4] M. A. Calderón et al., “Respiratory allergy caused by house dust mites: What do we really know?,” J. Allergy Clin. Immunol., vol. 136, no. 1, pp. 38–48, Jul. 2015.

[5] T. L. Grant, R. A. Wood, and M. D. Chapman, “Indoor environmental exposures and their relationship to allergic diseases,” J. Allergy Clin. Immunol. Pract., vol. 11, no. 10, pp. 2963–2970, Oct. 2023.

[6] R. S. Gruchalla et al., “Inner City Asthma Study: relationships among sensitivity, allergen exposure, and asthma morbidity,” J. Allergy Clin. Immunol., vol. 115, no. 3, pp. 478–485, Mar. 2005.

[7] L. K. Arruda, L. D. Vailes, V. P. Ferriani, A. B. Santos, A. Pomés, and M. D. Chapman, “Cockroach allergens and asthma,” J. Allergy Clin. Immunol., vol. 107, no. 3, pp. 419–428, Mar. 2001.

[8] J. A. Bernstein, J. S. Bernstein, R. Makol, and S. Ward, “Allergic rhinitis: A review: A review,” JAMA, vol. 331, no. 10, pp. 866–877, Mar. 2024.

[9] L. Pecoraro et al., “The role of environmental exposures in pediatric asthma pathogenesis: A contemporary narrative review,” Children (Basel), vol. 12, no. 10, p. 1327, Oct. 2025.

[10] W. J. Sheehan and W. Phipatanakul, “Indoor allergen exposure and asthma outcomes,” Curr. Opin. Pediatr., vol. 28, no. 6, pp. 772–777, Dec. 2016.

[11] J. D. Campbell, M. Brooks, P. Hosokawa, J. Robinson, L. Song, and J. Krieger, “Community health worker home visits for Medicaid-enrolled children with asthma: Effects on asthma outcomes and costs,” Am. J. Public Health, vol. 105, no. 11, pp. 2366–2372, Nov. 2015.

[12] E. T. Marshall, J. Guo, E. Flood, M. T. Sandel, M. D. Sadof, and J. M. Zotter, “Home visits for children with asthma reduce Medicaid costs,” Prev. Chronic Dis., vol. 17, no. 190288, p. E11, Feb. 2020.

[13] J. Krieger, L. Song, and M. Philby, “Community health worker home visits for adults with uncontrolled asthma: the HomeBASE Trial randomized clinical trial: The HomeBASE trial randomized clinical trial,” JAMA Intern. Med., vol. 175, no. 1, pp. 109–117, Jan. 2015.

[14] “2026 GINA Strategy Report,” Global Initiative for Asthma - GINA. Accessed: Aug. 29, 2026. [Online]. Available: https://ginasthma.org/2026-gina-strategy-report/

[15] E. C. Matsui and R. D. Peng, “2020 Updated Asthma Guidelines: Indoor allergen reduction,” J. Allergy Clin. Immunol., vol. 146, no. 6, pp. 1283–1285, Dec. 2020.

[16] National Asthma Education, Prevention Program, Third Expert Panel on the Diagnosis, and Management of Asthma, “Expert Panel Report 3: Guidelines for the Diagnosis and Management of Asthma,” NCBI Bookshelf. Accessed: Dec. 06, 2026. [Online]. Available: https://www.ncbi.nlm.nih.gov/books/NBK7232/

[17] C. D. Earle et al., “High-throughput fluorescent multiplex array for indoor allergen exposure assessment,” J. Allergy Clin. Immunol., vol. 119, no. 2, pp. 428–433, Feb. 2007.

[18] E. M. King et al., “A multi-center ring trial of allergen analysis using fluorescent multiplex array technology,” J. Immunol. Methods, vol. 387, no. 1–2, pp. 89–95, Jan. 2013.

[19] T. Grant, A. M. Rule, K. Koehler, R. A. Wood, and E. C. Matsui, “Sampling devices for indoor allergen exposure: Pros and cons,” Curr. Allergy Asthma Rep., vol. 19, no. 1, p. 9, Feb. 2019.

[20] A. K. Winn et al., “Efficacy of an in-home test kit in reducing dust mite allergen levels: results of a randomized controlled pilot study,” J. Asthma, vol. 53, no. 2, pp. 133–138, 2016.

[21] S. Bhattacharjee, S. Akter, and M. Moradi, “Factors affecting IEQ in housing: A systematic review of occupant perceptions and evaluations,” Buildings, vol. 16, no. 10, p. 2006, May 2026.

[22] N. N. Wimalasena, A. Chang-Richards, K. I.-K. Wang, and K. N. Dirks, “Housing risk factors associated with respiratory disease: A systematic review,” Int. J. Environ. Res. Public Health, vol. 18, no. 6, p. 2815, Mar. 2021.

[23] C. Brokamp, G. K. LeMasters, and P. H. Ryan, “Residential mobility impacts exposure assessment and community socioeconomic characteristics in longitudinal epidemiology studies,” J. Expo. Sci. Environ. Epidemiol., vol. 26, no. 4, pp. 428–434, Jun. 2016.

[24] “Mitigation of Colorimetric Variabilities in Smartphone-Assisted Diagnostic Reader Using Domain-Adaptation.” Accessed: Dec. 06, 2026. [Online]. Available: https://ieeexplore.ieee.org/document/10605788

[25] M. Colombo, L. Bezinge, A. Rocha Tapia, C.-J. Shih, A. J. de Mello, and D. A. Richards, “Real-time, smartphone-based processing of lateral flow assays for early failure detection and rapid testing workflows,” Sens. Diagn., vol. 2, no. 1, pp. 100–110, Jan. 2023.

[26] Balasubrahmaniam, N., Eward, E, Moore, W., Myers, H., Yankovitz, J., Luong, R., McCreary M., Newton, A., Dannemiller, KC}}, “Function-Based Species-Independent Detection of Mold Growth in Built Environments using RT-qPCR Assays,” In Review (2026), ACS Environmental Science & Technology.

[27] N. Balasubrahmaniam, J. C. King, B. Hegarty, and K. C. Dannemiller, “Moving beyond species: fungal function in house dust provides novel targets for potential indicators of mold growth in homes,” Microbiome, vol. 12, no. 1, p. 231, Nov. 2024.

[28] O. Us Epa, “Asthma Home Environment Checklist,” US EPA. Accessed: Aug. 29, 2026. [Online]. Available: https://19january2021snapshot.epa.gov/asthma/asthma-home-environment-checklist

[29] L. Cox, “The role of allergen immunotherapy in the management of allergic rhinitis,” Am. J. Rhinol. Allergy, vol. 30, no. 1, pp. 48–53, Jan. 2016.

[30] R. W. Hornung and L. D. Reed, “Estimation of average concentration in the presence of nondetectable values,” Appl. Occup. Environ. Hyg., vol. 5, no. 1, pp. 46–51, Jan. 1990.

[31] J. H. Lubin et al., “Epidemiologic evaluation of measurement data in the presence of detection limits,” Environ. Health Perspect., vol. 112, no. 17, pp. 1691–1696, Dec. 2004.

[32] F. Wilcoxon, “Individual comparisons by ranking methods,” Biom. Bull., vol. 1, no. 6, p. 80, Dec. 1945.

[33] C. Spearman, “The proof and measurement of association between two things,” Am. J. Psychol., vol. 15, no. 1, p. 72, Jan. 1904.

[34] Y. Benjamini and Y. Hochberg, “Controlling the false discovery rate: A practical and powerful approach to multiple testing,” J. R. Stat. Soc. Series B Stat. Methodol., vol. 57, no. 1, pp. 289–300, Jan. 1995.

[35] D. L. Rosenstreich et al., “The role of cockroach allergy and exposure to cockroach allergen in causing morbidity among inner-city children with asthma,” N. Engl. J. Med., vol. 336, no. 19, pp. 1356–1363, May 1997.

[36] “National Health and Nutrition Examination Survey 2005-2006 Data Documentation, Codebook, and Frequencies Allergens - Household Dust,” Center for Disease Control and Prevention. Accessed: Sep. 29, 2025. [Online]. Available: https://wwwn.cdc.gov/Nchs/Data/Nhanes/Public/2005/DataFiles/ALDUST_D.htm#DSXDP1LD

[37] B. Young et al., “Incorporating aeroallergen exposure metrics into clinical asthma care: A pilot study using A mixed-methods survey to assess aeroallergen knowledge, perceived asthma control, and mitigation strategies in households of children with asthma,” Pediatr. Allergy Immunol. Pulmonol., vol. 37, no. 4, pp. 89–97, Dec. 2024.

[38] J. Côté et al., “Influence of asthma education on asthma severity, quality of life and environmental control,” Can. Respir. J., vol. 7, no. 5, pp. 395–400, Sep. 2000.

[39] S. Sloan-Dennison et al., “Development of a surface enhanced Raman scattering lateral flow immunoassay with prolonged reproducibility and stability over time,” Analyst, vol. 151, no. 11, pp. 3130–3140, Jun. 2026.

[40] Y. Luo, M. Pehrsson, L. Langholm, M. Karsdal, A.-C. Bay-Jensen, and S. Sun, “Lot-to-lot variance in immunoassays-causes, consequences, and solutions,” Diagnostics (Basel), vol. 13, no. 11, p. 1835, May 2023.

[41] J. L. D. Nelis et al., “The efficiency of color space channels to quantify color and color intensity change in liquids, pH strips, and lateral flow assays with smartphones,” Sensors (Basel), vol. 19, no. 23, p. E5104, Nov. 2019.

