## Supplemental Information for "Machine Learning-Assisted Lateral Flow Immunoassays for Semi-Quantitative Assessment of Indoor Allergens in Residential Dust"

*Corresponding Author: Karen C. Dannemiller, Department of Civil, Environmental, & Geodetic Engineering, Division of Environmental Health Sciences, Sustainability Institute, The Ohio State University, Columbus, Ohio, USA. dannemiller.70@osu.edu. 614-292-4031, 2070 Neil Ave, 470 Hitchcock Hall, Columbus, OH 43210

**Table S1:** Overview of where allergens from house dust fell in the standard curve for each assay.

**Luminex Quantification Limit Summary**

| Allergen | N | Below LLOQ (%) | Above ULOQ (%) | Within Range (%) |
| --- | --- | --- | --- | --- |
| National Survey | | | | |
| Cockroach (Bla g 2) | 20 | 12 (60.0%) | 0 (0.0%) | 8 (40.0%) |
| Dust Mite (Der f 1) | 20 | 4 (20.0%) | 0 (0.0%) | 16 (80.0%) |
| Dust Mite (Der p 1) | 20 | 11 (55.0%) | 0 (0.0%) | 9 (45.0%) |
| Asthma Study | | | | |
| Cockroach (Bla g 2) | 57 | 20 (35.1%) | 0 (0.0%) | 37 (64.9%) |
| Dust Mite (Der f 1) | 57 | 22 (38.6%) | 0 (0.0%) | 35 (61.4%) |
| Dust Mite (Der p 1) | 57 | 37 (64.9%) | 0 (0.0%) | 20 (35.1%) |

**Table S2:** Overview of final measured allergens in house dust for both National Survey and Asthma Study samples.

**Allergen Concentrations**

Final concentrations (ng allergen/mg dust)

| Allergen | Method | N | Median (IQR) | Range | Mean | SD |
|---|---|---|---|---|---|---|
| National Survey | | | | | | |
| Cockroach (Bla g 2) | LFA | 20 | 0.00 (0.00-0.00) | 0.00-0.00 | 0.00 | 0.00 |
| Cockroach (Bla g 2) | Luminex | 20 | 0.00 (0.00-0.66) | 0.00-47.00 | 2.81 | 10.45 |
| Dust Mite (Der f 1) | LFA | 20 | 0.16 (0.00-3.07) | 0.00-5.01 | 1.56 | 1.90 |
| Dust Mite (Der f 1) | Luminex | 20 | 0.31 (0.02-1.07) | 0.00-2.19 | 0.64 | 0.75 |
| Dust Mite (Der p 1) | LFA | 20 | 0.03 (0.00-0.25) | 0.00-5.20 | 0.78 | 1.67 |
| Dust Mite (Der p 1) | Luminex | 20 | 0.00 (0.00-0.06) | 0.00-2.10 | 0.15 | 0.47 |
| Asthma Study | | | | | | |
| Cockroach (Bla g 2) | LFA | 57 | 0.00 (0.00-0.00) | 0.00-1.94 | 0.03 | 0.26 |
| Cockroach (Bla g 2) | Luminex | 57 | 0.03 (0.00-0.11) | 0.00-3.45 | 0.21 | 0.56 |
| Dust Mite (Der f 1) | LFA | 57 | 0.00 (0.00-0.00) | 0.00-9.02 | 0.48 | 1.48 |
| Dust Mite (Der f 1) | Luminex | 57 | 0.03 (0.00-0.27) | 0.00-2.12 | 0.26 | 0.48 |
| Dust Mite (Der p 1) | LFA | 57 | 0.00 (0.00-0.00) | 0.00-5.17 | 0.27 | 1.01 |
| Dust Mite (Der p 1) | Luminex | 57 | 0.00 (0.00-0.02) | 0.00-1.57 | 0.08 | 0.29 |

**Table S3:** Overview of values used to determine the limit of detection for LFA concentrations predicted from photo-based modeling of test to control line ratio.

Concentration Comparison vs Blank

Significance determined after Holm correction

| Analyte | Truth Conc. | Mean Blank | Mean Predicted | Difference | Raw P | Adjusted P | Significant |
|---|---|---|---|---|---|---|---|
| cockroach | 0.1 | 0.000 | 0.000 | 0.000 | NaN | NaN | NA |
| cockroach | 0.5 | 0.000 | 0.000 | 0.000 | NaN | NaN | NA |
| cockroach | 1.0 | 0.000 | 0.975 | 0.975 | 0.0001 | 0.0006 | Yes |
| cockroach | 2.0 | 0.000 | 0.843 | 0.843 | 0.0354 | 0.0399 | Yes |
| cockroach | 4.0 | 0.000 | 3.371 | 3.371 | 0.0200 | 0.0399 | Yes |
| cockroach | 7.0 | 0.000 | 7.342 | 7.342 | 0.0091 | 0.0272 | Yes |
| cockroach | 10.0 | 0.000 | 8.916 | 8.916 | 0.0003 | 0.0013 | Yes |
| derf1 | 0.1 | 0.000 | 0.000 | 0.000 | NaN | NaN | NA |
| derf1 | 0.5 | 0.000 | 0.000 | 0.000 | NaN | NaN | NA |
| derf1 | 1.0 | 0.000 | 0.450 | 0.450 | 0.1019 | 0.1019 | No |
| derf1 | 2.0 | 0.000 | 2.459 | 2.459 | 0.0251 | 0.0502 | No |
| derf1 | 4.0 | 0.000 | 5.198 | 5.198 | 0.0065 | 0.0194 | Yes |
| derf1 | 7.0 | 0.000 | 7.515 | 7.515 | 0.0004 | 0.0020 | Yes |
| derf1 | 10.0 | 0.000 | 7.788 | 7.788 | 0.0005 | 0.0020 | Yes |
| derp1 | 0.1 | 0.000 | 0.000 | 0.000 | NaN | NaN | NA |
| derp1 | 0.5 | 0.000 | 0.000 | 0.000 | NaN | NaN | NA |
| derp1 | 1.0 | 0.000 | 0.659 | 0.659 | 0.1955 | 0.1955 | No |
| derp1 | 2.0 | 0.000 | 1.299 | 1.299 | 0.0968 | 0.1936 | No |
| derp1 | 4.0 | 0.000 | 3.847 | 3.847 | 0.0463 | 0.1389 | No |
| derp1 | 7.0 | 0.000 | 6.447 | 6.447 | 0.0011 | 0.0042 | Yes |
| derp1 | 10.0 | 0.000 | 7.734 | 7.734 | 0.0006 | 0.0029 | Yes |

**Table S4:** Associations between home characteristics and Luminex allergen concentrations for the Asthma Study surveys.

**Table 4B. Associations between selected home characteristics and Luminex quantification status**

| Characteristic | Allergen | N | Odds ratio (95% CI) | P | FDR q |
|---|---|---|---|---|---|
| Cockroaches reported | Bla g 2 | 55 | Inf (0.22–Inf) | 0.544 | 0.961 |
| Visible dust | Bla g 2 | 54 | 0.23 (0.05–0.92) | 0.023 | 0.232 |
| Bedroom wall-to-wall carpet | Der f 1 | 57 | 0.59 (0.17–1.95) | 0.417 | 0.961 |
| Bedroom wall-to-wall carpet | Der p 1 | 57 | 0.51 (0.14–1.75) | 0.274 | 0.961 |
| Carpet in home | Der f 1 | 53 | 0.97 (0.28–3.37) | 1.000 | 1.000 |
| Carpet in home | Der p 1 | 53 | 0.53 (0.14–1.88) | 0.390 | 0.961 |
| Visible dust | Der f 1 | 54 | 1.02 (0.29–3.52) | 1.000 | 1.000 |
| Visible dust | Der p 1 | 54 | 1.43 (0.40–5.41) | 0.577 | 0.961 |
| Dust-mite covers | Der f 1 | 52 | 0.88 (0.25–3.12) | 1.000 | 1.000 |
| Dust-mite covers | Der p 1 | 52 | 0.80 (0.22–2.91) | 0.776 | 1.000 |

*Odds ratios compare Yes versus No survey responses for having a Luminex measurement within the laboratory quantifiable range. Fisher’s exact test was used because several exposure groups were sparse. A below-LLOQ result does not indicate confirmed absence of allergen.*

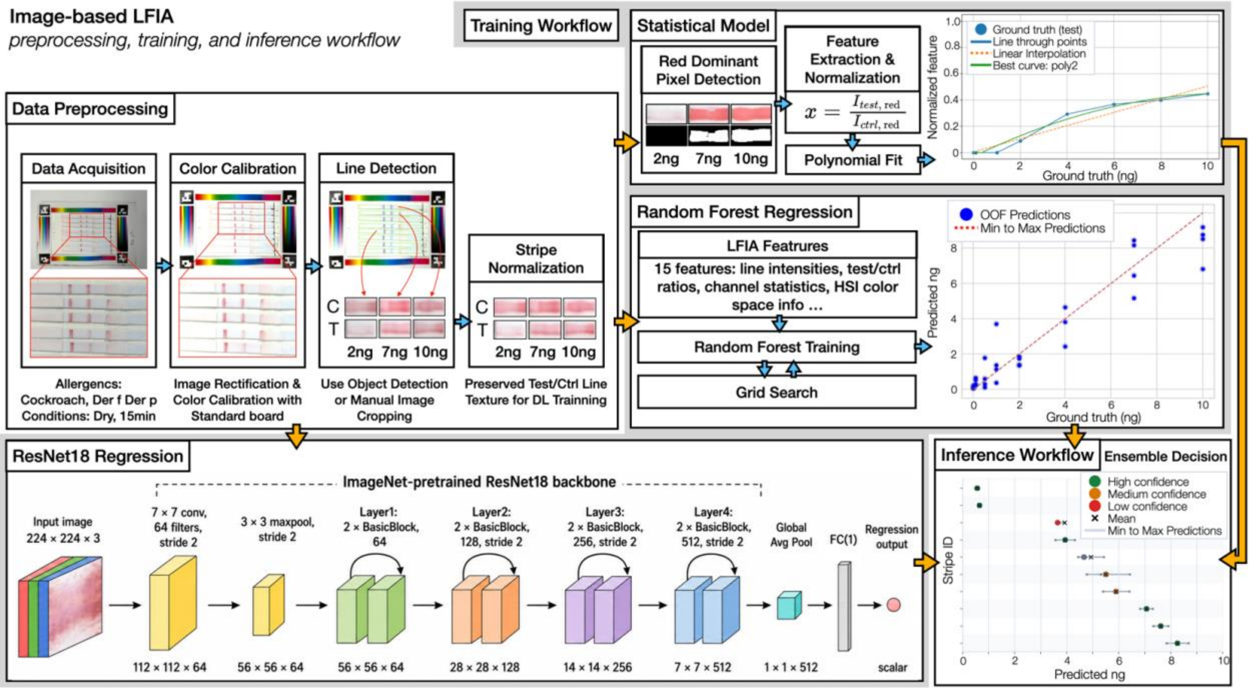


**Figure S1.** Image processing and workflow overview.

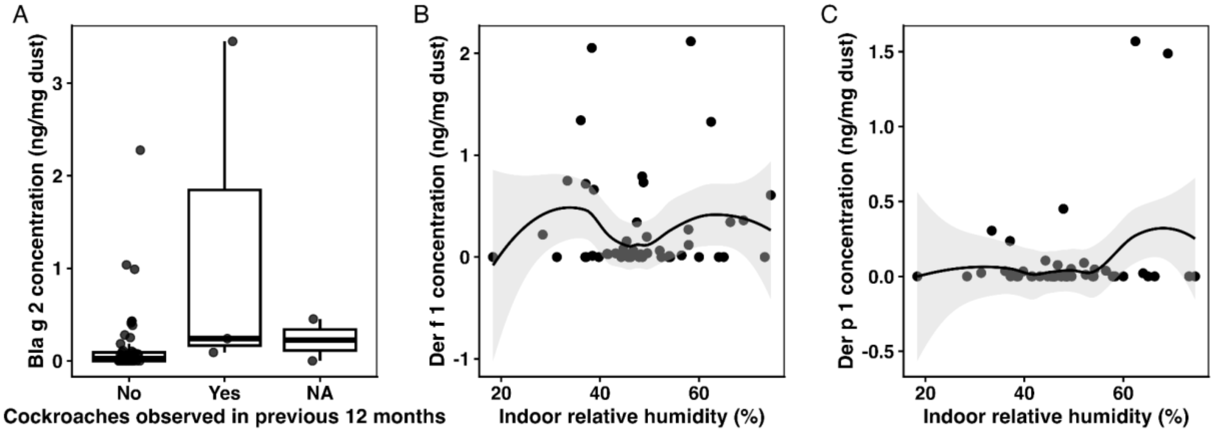


**Figure S2:** Associations between cockroach presence in past 12 months (**A**) and indoor relative humidity conditions for both dust mites (**B-C**) when compared to allergen concentrations as measured by Luminex in the Asthma Study participants.

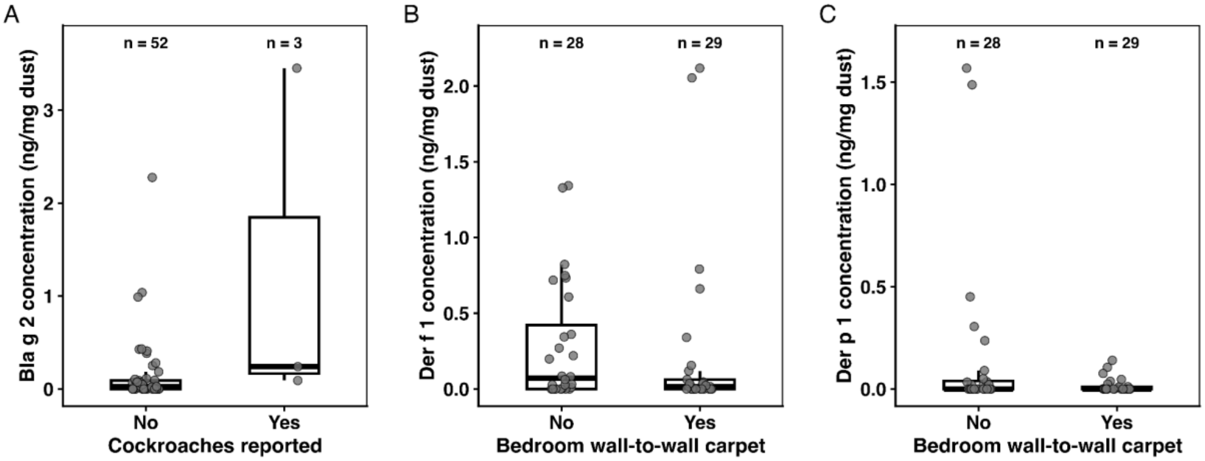


**Figure S3:** Associations between reported cockroaches in home (**A**) and bedroom wall-to-wall carpet (**B-C**) for allergen concentrations as measured by Luminex in the Asthma Study participants.
